# An ancient opsin duplication gives riodinid butterflies filter-free far-red vision in a divided eye

**DOI:** 10.64898/2026.12.04.771333

**Authors:** Gary D. Bernard, Jennifer Sanchez Soriano, Domen Lazar, Emelie Svensson, Ash M. Rosales, Sara M. Plesser, Karolina Pehrson, Marko Ilić, Jean-Marc Lassance, Alina G. Freire-Fierro, Naomi E. Pierce, Primož Pirih, Gregor Belušič, Adriana D. Briscoe, Marjorie A. Liénard

**Author notes:** Correspondence to Primož Pirih, Gregor Belušič, Adriana D. Briscoe, Marjorie A. Liénard. equal contributions (Jennifer Sanchez Soriano, Domen Lazar). equal contributions (Primož Pirih, Gregor Belušič, Adriana D. Briscoe, Marjorie A. Liénard). **Competing Interest Statement:** The authors declare no competing interests.

## Abstract

Red-sensitive vision has evolved repeatedly in butterflies, most often by pairing a long-wavelength (LW) rhodopsin with red-transmitting filter pigments that shift its sensitivity at the cost of light capture. Metalmark butterflies (Riodinidae) took a different route. We show that the two tandemly arranged LW opsin genes of *Apodemia* arose from a duplication that pre-dates the radiation of the subfamily Riodininae: all 12 riodinine species sampled from four tribes retain both paralogues. Spectroscopy, pupillometry and intracellular recordings identify a blue-green rhodopsin (λ_max_ 505 nm) and a far-red rhodopsin (λ_max_ 600 nm), the latter acting without filtering pigments. *In situ* hybridization shows that *LWRh1* is expressed in photoreceptors R3–8 of the dorsal eye and *LWRh2* in R3–8 of the equatorial and ventral eye, separated by a narrow band of mixed *LWRh1/LWRh2* ommatidia 25–40° above the equator. The eye contains two trichromatic systems: a UV–blue–green system viewing the sky, and a UV–blue–red system viewing the horizon and the ground. Receptor-noise modelling suggests that the two systems emphasize different components of the same scene, with the ventral system performing better at separating wings of conspecifics from host-plant backgrounds. Together with the blue-opsin duplication and LW tuning of the sister family Lycaenidae, our results show that these butterfly families used different genes to expand long-wavelength color vision chiefly by opsin duplication and tuning rather than by filtering.

**Significance Statement:** Seeing red is useful but challenging: most butterflies solve this by employing screening pigments that filter light before it reaches photoreceptors with green-peaking visual rhodopsins, sacrificing absolute sensitivity. Metalmark butterflies duplicated a long-wavelength rhodopsin early in their evolution, tuning one copy to 600 nm, the most red-shifted unfiltered visual rhodopsin found in butterflies. *Apodemia* unites two trichromatic color vision systems within one eye. Its dorsal eye photoreceptors contain ultraviolet, blue and green rhodopsins while the ventral system employs red photoreceptors with a red-shifted rhodopsin without screening pigments. Their sister family, the lycaenids, extended long-wavelength vision through blue-opsin duplication and tuning. These lineages reveal convergent opsin-based routes to longer-wavelength vision, highlighting how gene duplication and retinal regionalization expand animal color vision.

## Introduction

A recurring notion that insects cannot see red as they only have UV, blue and green-sensitive photoreceptors, is an echo of the honeybee color vision blueprint. In fact, many insects, and especially many butterflies do see red, but most do so indirectly. The principal route by which red vision has evolved convergently in butterflies is for red receptors to combine red-transmitting screening pigments lined along the rhabdoms as the filter for a green-peaking long-wavelength (LW) visual pigment (1). The screening pigments absorb shorter wavelengths, red-shifting and narrowing the sensitivity spectrum at the expense of absolute sensitivity (2–4). This way, a single LW visual pigment can be used to implement two color channels. An alternative is to duplicate opsin genes and tune the rhodopsin absorption peak through changes of the opsin amino acid sequence, hence opsin duplications are widespread in Lepidoptera (5–7).

The apposition eyes of butterflies consist of several thousands of visual units, the ommatidia, each containing nine photoreceptors (R1-R9). R1-R2 are distal cells (long visual fibres), R3-R8 are proximal cells (short visual fibres, corresponding to outer photoreceptors of Diptera), and R9 is the basal cell (**Fig. 1A**). Cells R1-R2 express ultraviolet and blue absorbing rhodopsins, while LW pigments are typically, but not exclusively, expressed in photoreceptors R3-9 (**Fig. 1B**), and have their absorption peaks between 520 and 575 nm (8). Butterfly rhodopsins, like those of Diptera, are based on 3-hydroxyretinal (A3) (9). The red color channel is implemented in the ommatidia screened with red-transmitting pigments through the diagonal photoreceptors R5-8 in the tiered retina of Pieridae and Papilionidae (2), or through the basal photoreceptor R9 in Nymphalidae (3) (**Fig. 1A**).

In many butterflies, a colorful eyeshine can be observed with an epi-illumination microscope. The eyeshine is due to the light being reflected by the multi-layered tapetum at the bottom of each ommatidium (10, 11). Deep red-colored ommatidial shine is indicative of the presence of stable screening pigments lining the rhabdoms (12, 13). The eyeshine also enables spectroscopic measurements of photochemical conversion between the bistable rhodopsin and metarhodopsin, as well as measurements of pupil closure, a physiological response whose action spectrum is closely related to rhodopsin absorption spectrum ((14); SI Appendix, Spectroscopy Methods). Measurements of rhodopsin photoconversion and of the pupillary response in *Apodemia*, a genus of metalmark butterflies (Riodinidae), showed that the main visual pigment of the ventral eye absorbs maximally near 600 nm (15). Pupil action spectra pointed to a second rhodopsin absorbing between 500 and 530 nm, but its spectral properties could not be measured spectroscopically because its rhodopsin and metarhodopsin absorb at similar wavelengths (16). Duplicated *LWRh* opsins were later identified in *A. mormo* (5, 17), and photochemical experiments indicated green- and red-absorbing rhodopsins in several *Apodemia* taxa, including *A. virgulti*, *A. duryi*, *A. mormo* and *A. palmerii* (5, 18). On the basis of amino acid sites associated with spectral shifts in other visual pigments, *LWRh1* was proposed to encode the green and *LWRh2* the red rhodopsin (5, see also 19).

*Apodemia* is the northernmost radiation of the tribe Emesidini (Riodinidae: Riodininae) (**Fig. 1B**) (20, 21) and one of only two riodinid lineages to have colonized the Nearctic from the family’s Neotropical centre of diversity (22). The Mormon metalmark complex, which includes the endangered Lange’s metalmark *A. mormo langei*, comprises eight species in a recent genomic revision (23), with large genomic divergence among populations (24, 25). Adults form small, sedentary populations in semi-arid scrub, larvae feed largely on buckwheats (*Eriogonum* spp.; see also SI Appendix *Background* and Table S1), and males are perching while females are patrolling (26).

Riodinidae is the sister family of Lycaenidae (**Fig. 1B**), whose members have expanded long-wavelength vision mainly through the opsins themselves. Lycaenids duplicated the blue opsin, tuned one copy towards green (27–30), and red-shifted their single LW rhodopsin (30). Whether riodinids followed a comparable path has remained unclear, because several basic questions about the *Apodemia* system were open: when did the *LWRh* duplication arise; which paralogue encodes which spectral receptor; how are the paralogues distributed across the retina; and is the far-red receptor truly free of filtering pigments? Here, we place the duplication in a phylogenetic and genomic context across Riodinidae, map the expression of the two paralogues across the eye, characterize the photochemistry and spectral sensitivity of the photoreceptors, and use receptor-noise modelling to ask which objects in the butterfly’s own environment each part of the eye discriminates better.

## Results

### An ancient tandem duplication of the LW opsin gene in Riodininae

*Apodemia virgulti* (Riodininae) *LWRh1* and *LWRh2* are tandemly duplicated autosomal genes, separated by 3,293 base pairs (bp), with conserved exon–intron structure (nine exons and eight introns each) and canonical GT–AG splice junctions (**Fig. 1C**). *LWRh1* spans 19,931 bp and *LWRh2* 16,162 bp. Interestingly, the genome of *Hamearis lucina* (Nemeobiinae) contains three *LW* opsin genes on two autosomes. One copy is located on the chromosome homologous to the *A. virgulti* scaffold carrying the tandem *LWRh1*–*LWRh2* pair, whereas the other two genes form a separate tandem pair on another chromosome (SI Appendix, Fig. S1A).

**Figure 1.**
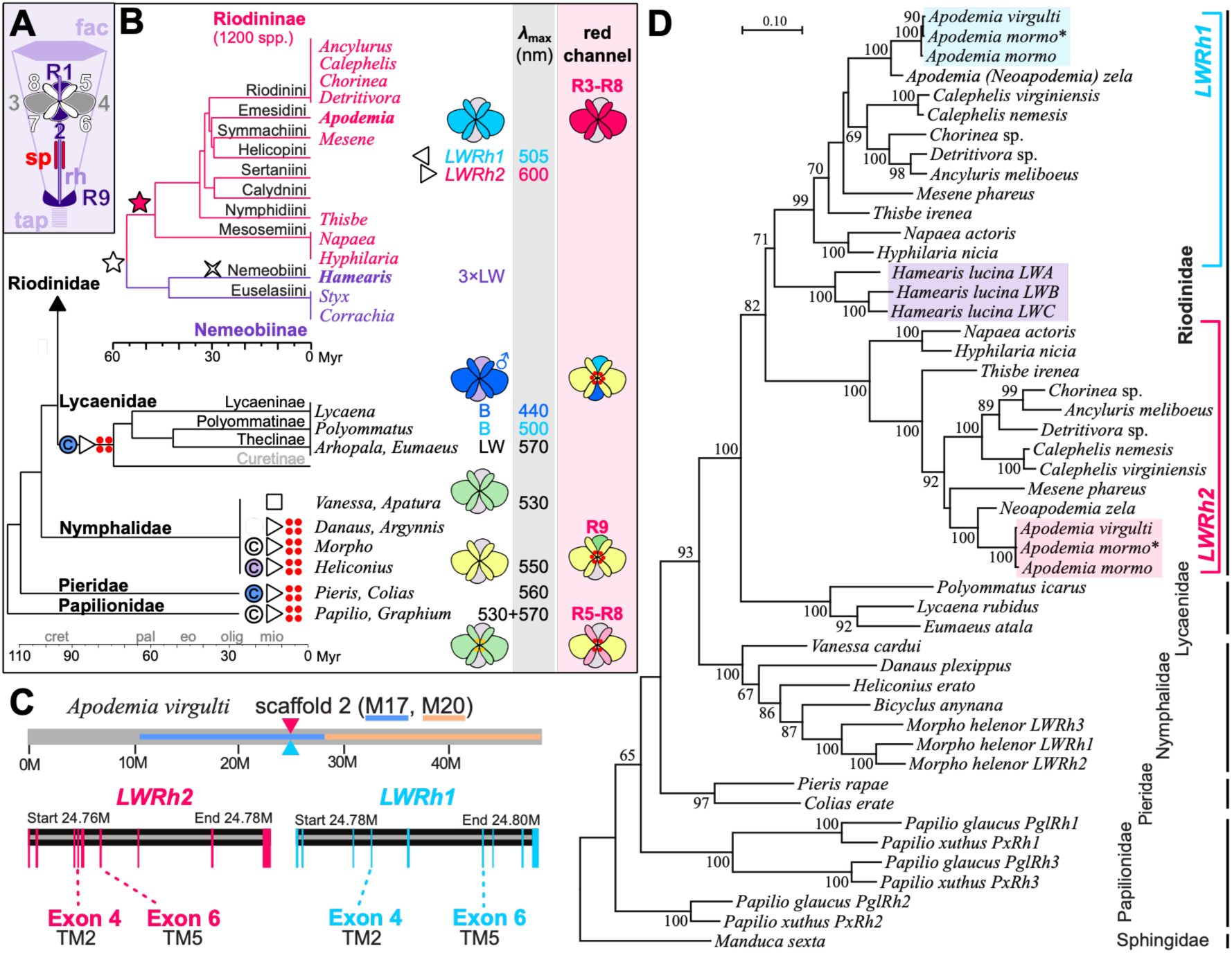
Convergent opsin-based routes to expanded long-wavelength color vision in the butterfly families, genomic organization and phylogeny of riodinid long-wavelength opsins. (A) Simplified scheme of a generic butterfly rhabdom, vertical photoreceptors (R1,R2; long visual fibres that terminate in the medulla) usually express UV or B opsins; horizontal (R3,R4) diagonal (R5-8) and basal (R9) photoreceptors usually express LW opsins; facet (*fac*), screening pigment (*sp*), rhabdom (*rh*), tapetum (*tap*). (B) Simplified cladogram phylogeny of butterfly families with apposition eyes, based on (20, 22). Riodinid tribe classification follows after Seraphim et al., 2018 (20), including placement of Euselasiini into the Nemeobiinae subfamily. Families Papilionidae, Pieridae, Nymphalidae and Lycaenidae build red receptors with lateral filter pigments (*red dot quadruplets*). In Pieridae and Papilionidae, the red channel is implemented in the screened ommatidia through the diagonal photoreceptors R5-8 in the tiered retina, and in Nymphalidae through the basal photoreceptor R9. The red receptors usually have relatively narrow sensitivity peaks at 600∼640 nm. The photoreceptors R3-R9 in the non-screened ommatidia usually employ the same LW rhodopsin. In these families, red vision is concurrent with a shift of LW rhodopsin peak absorption wavelength from presumably ancestral ∼530 nm towards 550∼570 nm (2–4). Duplication of *UVRh, BRh, LWRh* genes (*violet, blue, white ©* symbols); presumed ancestral tuning of LW rhodopsin (520 nm, *open square*), its shift towards red (*right arrow*), shift towards blue (*left arrow*). Possible duplication of *LWRh2* on the stem of the family Riodinidae (*white star*) with subsequent loss of *LWRh2* in *Hamearis* (Nemeobiina, *white cross*) as suggested by the maximum-likelihood gene tree in (D); possible duplication in the stem of the subfamily Riodininae (*red star*) favoured by synteny. *Styx* and *Corrachia* groups remain unsampled. (**C**) Genes for *LWRh1* (*cyan*) and *LWRh2* (*red*) each have nine exons and eight introns, and lie 3,293 bp apart on the 48.99-Mb scaffold 2 within Merian element M17 (SI Appendix, **Fig. S1A**). (**D**) Maximum-likelihood phylogeny of lepidopteran *LWRh* genes (1,170 nucleotide positions; GTR+G+I; MEGA12 (31)), see also ultra-fast ML bootstrap analysis for alternative *H. Lucina* placement (SI Appendix, **Fig. S1B**). *LWRh1* and *LWRh2* are present in all 12 sampled members of the subfamily Riodininae; *Hamearis lucina* (Nemeobiinae) has three copies, one on Merian chromosome elements M17 and M3 (SI Appendix, **Fig. S1B**). GenBank accession numbers are listed in SI Appendix, Supplementary methods.

A maximum-likelihood phylogeny of lepidopteran LW opsins recovered a single *LW* in lycaenids and two *LW* opsins in all 12 sampled species from five tribes (Riodinini, Mesosemiini, Symmachiini, Nymphidiini and Emesidini (**Fig. 1B-D**; SI Appendix, Fig S1B and Table S2) (21, 32). The three opsin copies found in *H. lucina* formed a sister clade to the *LWRh1* clade with bootstrap support 71%, with *LWRh2* being a sister clade to both with 82% bootstrap support. Alternatively, constraining the gene topology to place the *Hamaeris* sequences as an outgroup to the LW1/LW2 clades in an ultra-fast ML analysis yields no significant difference in an approximately unbiased (AU) test between the two phylogenies (p_codon_= 0.341; p_aa_= 0.195) (SI appendix, Fig. S1B). Together these gene trees support two possible scenarios: a duplication on the stem of Riodinidae, before the divergence of Nemeobiinae and Riodininae (**Fig. 1B**, *white star*), followed by loss of the *LW2* orthologue in the lineage leading to *Hamearis* (*white cross*) or a duplication on the stem of Riodininae with *LWRh2* then evolving rapidly and drawing the slower-evolving *Hamearis* sequences towards *LWRh1*. Synteny favours the latter scenario, because only a single *Hamearis* opsin occupies the chromosomal position on the Merian element M17 homologous to the position of the *Apodemia* tandem pair (SI Appendix, Fig. S1A). *LWRh1* and *LWRh2* further differ at several fixed amino acid positions across the transmembrane regions sequenced in all examined species, consistent with fixed divergence soon after duplication (SI Appendix, Fig. S2).

### The two paralogues are expressed in complementary halves of the eye

Double *in situ* hybridization in *A. mormo* males and females showed that the two LW opsins are expressed in eye photoreceptors R3–8 but not in R1–2 (**Fig. 2 A-C)**. In dorsal ommatidia, R3–8 expressed only *LWRh1*, whereas in the equatorial and ventral eye, R3–8 expressed only *LWRh2* (**Fig. 2C-E**). In the transition band, *LWRh2* was expressed in the horizontal photoreceptors R3–4 and *LWRh1* mostly in the diagonal photoreceptors R5–8; the two mRNAs were colocalized in some R3–4 photoreceptors (**Fig. 2E**, SI Appendix, Fig. S3). The expression pattern did not differ between males and females. Opsin expression in basal photoreceptors R9 was not resolved.

In both males and females of *A. mormo* and *A. virgulti*, the eyeshine appeared blue-green in the dorsal eye above +40° elevation, yellow-orange in the transition band between about +40° and +25°, and red in the equatorial and ventral eye (**Fig. 2F,G**). The *LWRh* opsin expression domain matches the region of blue-green eyeshine, and the *LWRh2* domain the red eyeshine.

**Figure 2.**
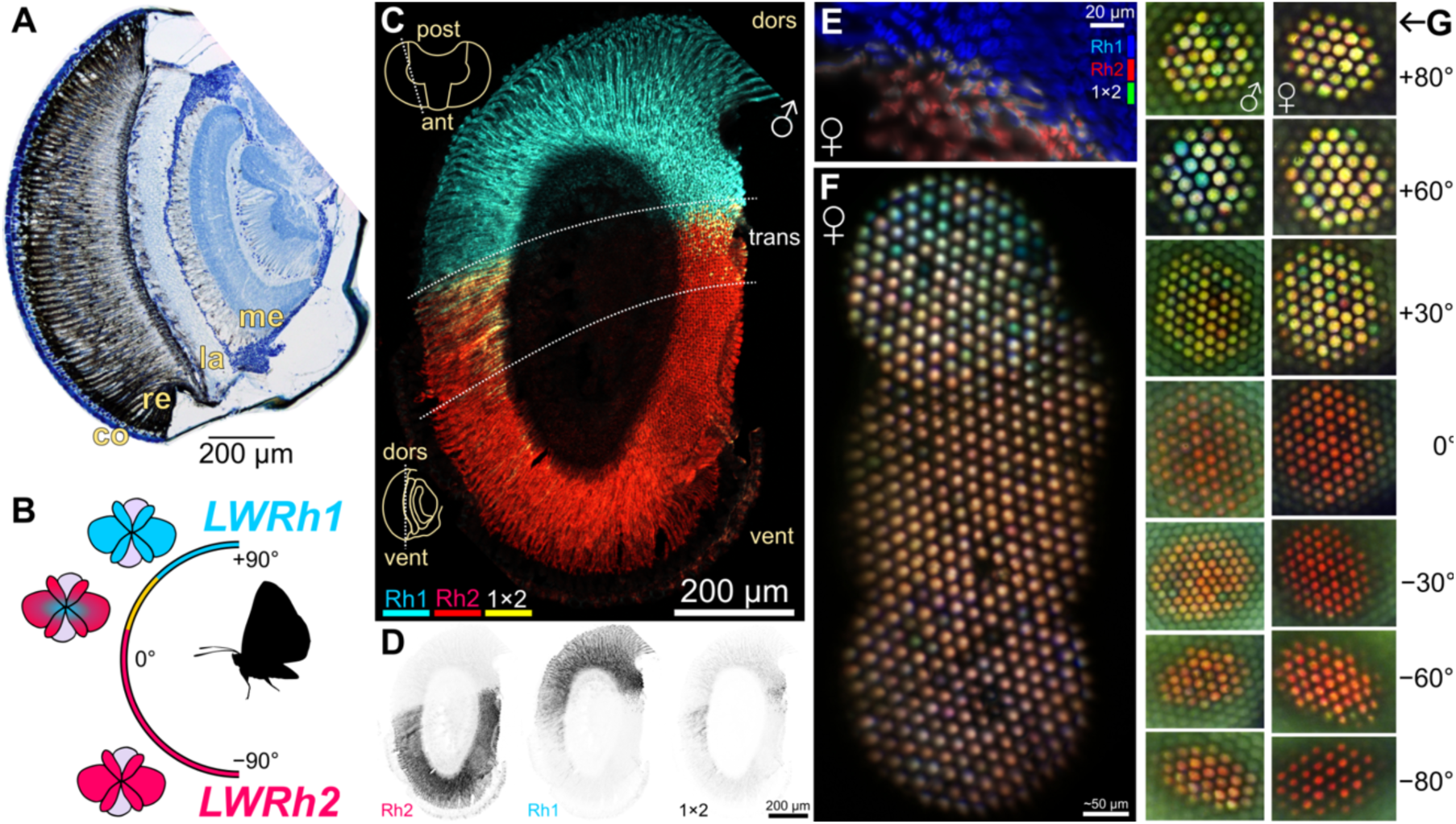
Dorso-ventral regionalization of the *Apodemia* eye. **(A)** Azur-stained histological section of the eye, cornea, retina, lamina, medulla (*co*, *re*, *la*, *me*). **(B)** Schematic representation of the expression pattern of opsins *LWRh1* (cyan) and *LWRh2* (red). The two opsins are both expressed in the transition zone (yellow). **(C)** In situ hybridization from a deep section of *A. mormo* male eye. Fluorescent signal of *LWRh1* (*Rh1,* cyan channel, anti-DIG/Cy3), *LWRh2* (*Rh2,* red channel, anti-FITC/Cy5), coexpression (yellow channel, multiplied and scaled fluorescence signals). Transition zone (*trans*, *white dotted lines*). *Insets* show an approximate section orientation; *post* (posterior), *ant* (anterior), *dors* (dorsal), *vent* (ventral). **(D)** Fluorescence channels from (C), shown in inverted grayscale. **(E)** In situ hybridization in *A. mormo* female equatorial transition zone, fluorescent signal of *LWRh1* (*Rh1*, blue channel, anti-DIG/Cy3), *LWRh2* (*Rh2*, red channel, anti-FITC/Cy5), coexpression (mapped to green channel, *R+G+B=W*, appears white). See also SI Appendix, **Fig. S3**. **(F)** Wide-field view of a partially bleached female *A. virgulti* eyeshine across ∼40 rows of ommatidia (approx. +60° to -20°), composed from four registered images. (**G**) The eysehine of *A. mormo*, recorded from eye patches from dorsal (+80°) to ventral (-80°) elevations. The reddish or pinkish ventral eyeshine is due to broadband tapetal relfectance combined by absorption of metarhodopsin. Scale bars 200 μm (ACD), 20 μm (E), ∼50 μm (F).

### A 600-nm rhodopsin acting without filters ventrally, and a 505 nm rhodopsin dorsally

The partially bleached eyeshine did not exhibit red ommatidia (**Fig. 2F**) and the reflectance spectra in the equatorial–ventral eye were broadband indicating the absence of screening pigments. The absorbance difference spectra of the red-shifted LW rhodopsin and its metarhodopsin were obtained with two independent spectroscopic methods (SI Appendix, *Spectroscopy*) and gave consistent estimates of a rhodopsin absorbing maximally at 600 nm (598–604 nm) and its metarhodopsin absorbing maximally near 510 nm. The ratio of metarhodopsin to rhodopsin peak absorption, *q*_α_. ∼ 1.34 (**Fig. 3A-B**) is similar to that reported for other butterfly LW visual pigments (1.25 to 1.30) (33) and does not seem to correlate with the red shift of rhodopsin.

**Figure 3.**
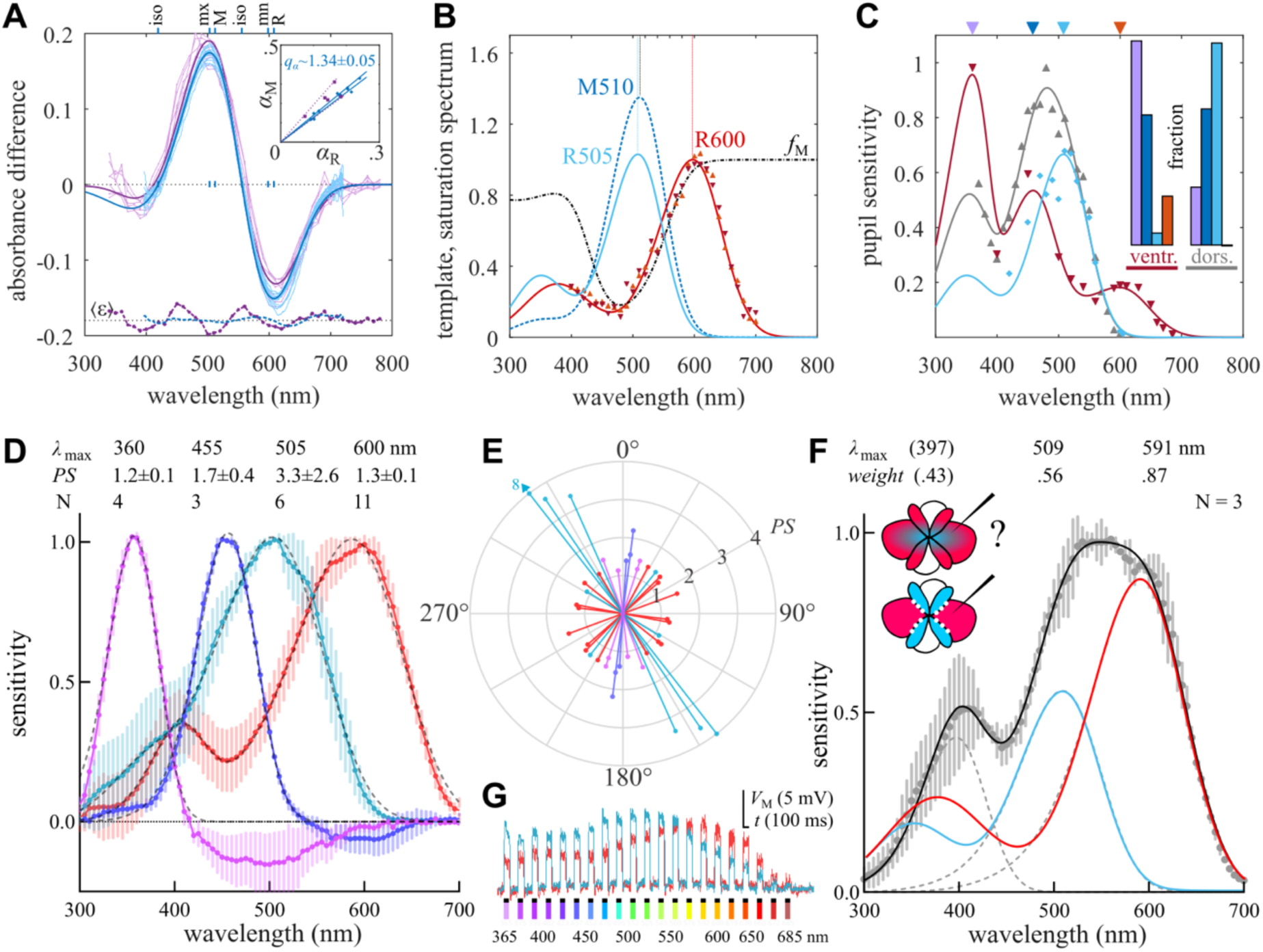
Spectral identity of the *Apodemia* photoreceptors. **(A)** Absorbance difference spectra from the ventral eye obtained using low light scanning spectroscopy (*purple hairtraces*) and broadband spectroscopy (*blue hairtraces*), scaled to their average using least squares. Estimated Govardovskii template difference models (*blue, purple thick traces*), average fit error (*ε*, *dashed traces*). *Inset,* scatterplot of rhodopsin and metarhodopsin component amplitudes (*purple squares, blue diamonds),* metarhodopsin to rhodopsin alpha peak absorption ratio (broadband spectroscopy: *q*_α_∼1.34±0.05 (mean±SD); low-light spectroscopy *q*_α_∼1.60±0.35). **(B)** Govardovskii template spectra of rhodopsin R505 (*sky trace*, obtained from C), and of rhodopsin R610, its metarhodopsin M510 (*red solid, black dashed trace*, obtained from A) and the saturation spectrum (*f*_M_, *dash-dotted trace*). Normalized absorption spectra of red rhodopsin from a male (*orange up triangles*) and female (*dark red, down triangles*) *A. virgulti*, measured using a partial bleach approach. Template parameter estimates listed in SI Appendix, **Table S3**. **(C)** Pupil sensitivity spectrum of dorsal green photoreceptors (*sky diamonds*) isolated using dim yellow monitoring light, peak estimated to ∼505 nm. The ordinate shows the normalized inverse of the monochromatic photon flux needed to elicit criterion pupillary responses. Compound pupil sensitivity spectra measured in the ventral eye (*dark red triangles*) and the dorsal eye (*gray triangles*) using dim white monitoring light. The compound response is fitted with a sum of four Govardovski templates; arrows indicate constrained template peaks. *Inset,* fractional contributions to the dorsal and ventral compound pupillary responses by the four photoreceptor classes. See also SI Appendix, **Fig. S4**. **(D)** Spectral sensitivities of *A. virgulti* photoreceptors peaking in the ultraviolet, blue, green and red (*colored curves and bars*, m ± SD; *N* = 4, 3, 6, 11 cells), fitted with Govardovskii templates (dashed black curves; peak wavelengths {360, 455, 505, 600 nm}; template fits for red and green photoreceptors passed goodness-of-fit tests, *p* > 0.8). Corresponding polarization sensitivity ratios (PS, mean ± SD) {1.2 ± 0.1, 1.7 ± 0.4, 3.3 ± 2.6, 1.3 ± 0.1}. **(E)** Angular maxima (*φ*_max_) and PS of individual cells shown as orientation and length of radial lines. (**F**) Three cells from the transition band, fitted with a weighted sum of α-peak templates (509 and 591 nm, weights 0.56 and 0.87; the third peak in the model (397 nm, weight 0.43) accounted for the β-peaks and does not represent a separate pigment. Circles and bars, mean ± SD. *Inset* shows two possible mechanisms of sensitivity broadening: coexpression of rhodopsins, or electrophysiological receptor coupling. (**G**) Representative membrane voltage traces from ventral (*red trace*) and dorsal (*cyan trace*) LW receptors obtained with pulsed LED stimulation (see also SI Appendix, **Fig. S5**).

The green rhodopsin of the dorsal eye could not be resolved spectroscopically, implying that its metarhodopsin absorbs at nearly the same wavelength as the rhodopsin. Its sensitivity was instead isolated from the pupil response spectrum measured using dim yellow (>550 nm) monitoring light (SI Appendix, *Spectroscopy*). The spectrum was well fitted by a rhodopsin template peaking close to 505 nm (**Fig. 3C**). Compound pupil sensitivity spectra were measured with dim white monitoring light (SI Appendix, Fig. S4) and fitted by a sum of four templates with peaks constrained to 360, 455, 505 and 600 nm (**Fig. 3C**). The 600-nm component was present in the ventral but absent from the dorsal pupil response. The UV and blue components of the compound pupil responses were large, likely due to the higher transduction gain of these receptors (SI Appendix, Fig. S4).

### Intracellular recordings reveal two trichromatic systems

We analysed 27 stable intracellular recordings from photoreceptors of three *A. virgulti* females; cells with peak sensitivity in the ultraviolet (UV; *λ*_max_ ≈ 360 nm; *N* = 4) and in the blue (B; *λ*_max_ ≈ 455 nm; *N* = 3) exhibited negative responses near 500 and 600 nm, respectively (**Fig. 3D**). UV and blue photoreceptors had low and moderate polarization sensitivity (PS), respectively (PS ∼ 1.2, PS ∼ 1.7) with angular maxima aligned with the vertical eye axis, consistent with being the long visual fibres R1–2 (**Fig. 3E**). In the ventral retina, the sensitivity of LW photoreceptors peaked in the red (R; λ_max_ ∼ 600 nm; *N* = 11), with low PS∼1.3 and angular maxima along the horizontal or diagonal axes, as expected for short visual fibres R3–8. In the dorsal retina, R3–8 peaked in the blue-green (G; λ_max_ ∼ 505 nm; *N* = 6), and had high polarization sensitivity (PS ∼ 3.3; one cell exhibited very high PS∼8). The sensitivity spectra of these cells could be fitted by single rhodopsin templates, indicating that their sensitivities are not appreciably modified by screening pigments or electrical coupling (**Fig. 3D**). Interestingly, the photoreceptors recorded in the transition band had broader sensitivity spectra that could be fitted by a combination of templates peaking at 509 and 591 nm (*N*=3, **Fig. 3F**). The broadened sensitivity spectra of these cells can be explained by electrical coupling between neighbouring R3–8 cells expressing different opsins, via coexpression of green and red rhodopsin as observed in some R3-R4 photoreceptors (**Fig. 2E**; SI Appendix, Fig. S3), or a combination of both. Taken together the recordings show that the compound eye of *A. virgulti* females is divided into an equatorial–ventral zone with red-peaking receptors R3–8, and a dorsal zone with blue-green-peaking R3–8 receptors, separated by a transition band of ommatidia. We additionally recorded from three lamina monopolar cells (LMC) in the ventral eye (**Fig. 3G**). The fine-resolution spectral sensitivity recorded from one LMC could be fitted by a template consistent with the input coming only from red photoreceptors (SI Appendix, Fig. S5).

### The dorsal and ventral eye parts are suited to discriminate different object pairs

To place visual pigment sensitivities in an ecological context, we measured reflectance spectra of *A. mormo* wings and of flowers and vegetative tissues of its main larval host plant, *Eriogonum fasciculatum*, revealing clear differences among these visual stimuli (**Fig. 4A**). Vegetative objects (leaves and stems) generally showed low reflectance at short-wavelengths and increased reflectance at longer wavelengths. Flower objects were more variable and often showed increased reflectance in the middle and long-wavelength regions, especially past the red edge nearing 700 nm. Wing surfaces had low reflectance at short wavelengths and generally lower reflectance than the plant parts at longer wavelengths. Reflection and absorption spectra measured from single scales indicated melanin pigment in brown scales, and pigment maximally absorbing at 450 nm in orange scales, reflecting longer wavelengths up to 800 nm (SI Appendix, Fig. S6, Table S4).

In order to understand how the dorsal and the ventral eye could discriminate the same ground-level scene containing conspecifics and host plants, we modelled the two trichromatic systems, based on the UV, blue, and respectively green (R505) and red (R600) photoreceptors. The photon catch of photoreceptors was calculated by multiplying the reflectance spectra with the daylight illuminant D65 and the spectral sensitivities taken from **Fig. 3D**. The noise to signal ratio (NSR) of receptors was obtained from intensity-response functions (SI Appendix, Fig. S7). The receptor-noise limited model used Weber fractions, *i.e*. the smallest detectable contrasts were about 14%, 12%, 4% and 4% for UV, B, G and R receptor channels, respectively (SI Appendix, Table S5).

Four visual systems were modeled: the dorsal and ventral trichromatic systems (ultraviolet-blue-green, UBG; ultraviolet-blue-red, UBR), and the dorsal green and ventral red achromatic channels (G, R). The 16 object categories (**Fig. 4A**, SI Appendix, Table S4) formed 120 object pairs, for which chromatic (Δ*S*) and achromatic (luminance) contrasts (Δ*L*) were calculated for and expressed in JND (just noticeable difference) units (SI Appendix, Fig. S8A-B). For most object pairs, the chromatic contrast exceeded the threshold of 1 JND (SI Appendix, Fig. S8A). The strongest chromatic contrasts generally involved flower categories whereas the lowest chromatic contrasts in both chromatic visual system models were between similarly colored vegetative tissues and between wing surfaces.

Multi-dimensional scaling (MDS) projection of chromatic contrasts for the dorsal and the ventral systems shows wings as a discrete focal group (**Fig. 4B-C**, SI Appendix, Fig. S8C-D). The separation of loci of wing objects from other objects appears to be larger in the ventral than in the dorsal chromatic system, indicating that conspecific wings are highly distinguishable from vegetative tissues especially by the ventral eye.

**Figure 4.**
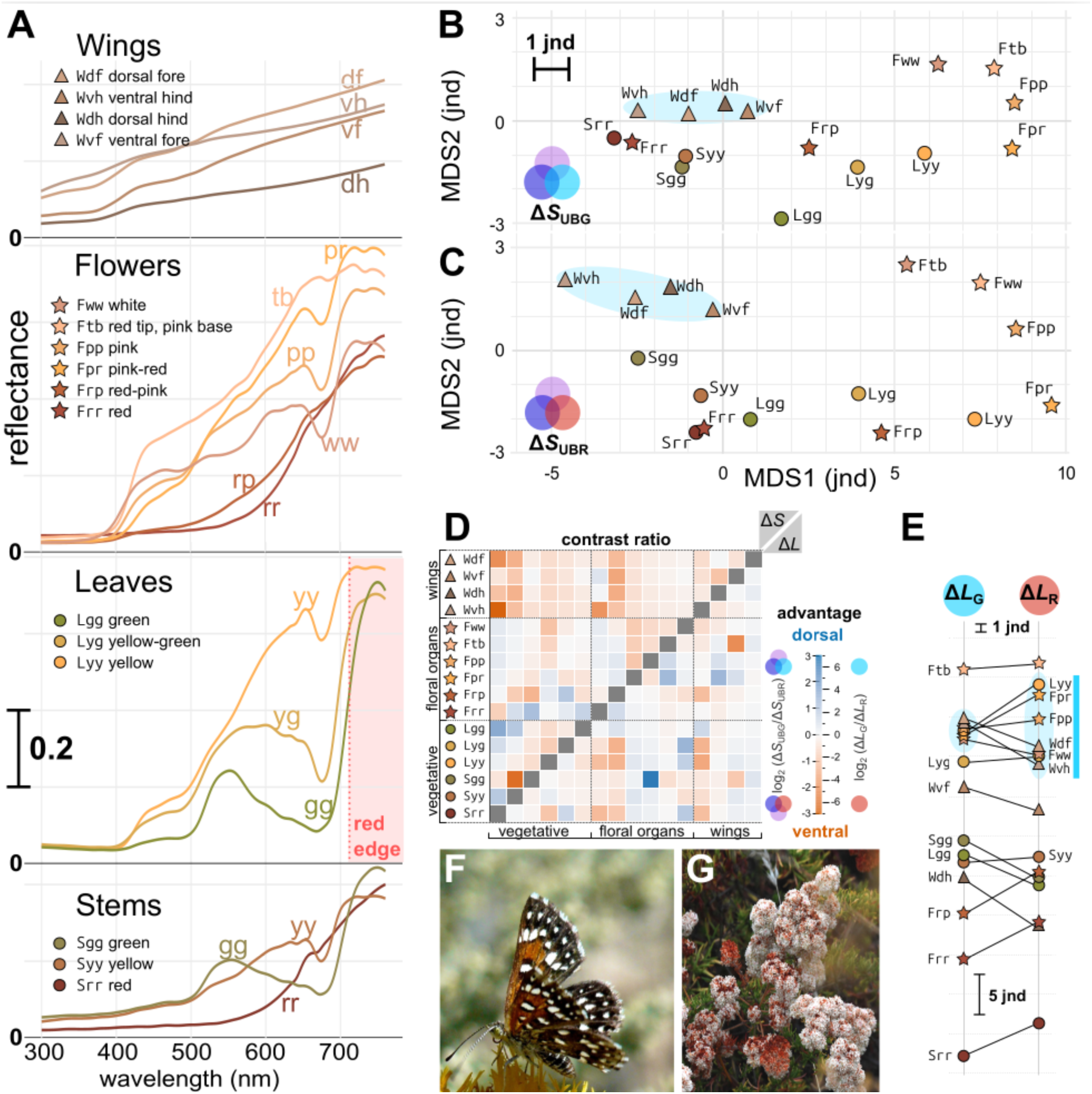
How do the dorsal and ventral systems see the same scene? **(A)** Pooled reflectance spectra of *A. mormo* wing surfaces and *E. fasciculatum* flowers, leaves and stems. Trace colors are modelled as human-visible colors under D65 illumination. **(B,C)** Chromatic contrasts (Δ*S*) in JND units, predicted for the dorsal UBG (B) and ventral UBR (C), shown as projections in multidimensional scaling (MDS) coordinates. Wing loci (*sky ellipses*). Axes are arbitrary. Tight point clusters within one JND in either axis direction indicate objects that are hardly discriminable. **(D)** Comparison of contrasts between the two systems for all object pairs. *Upper triangle*: chromatic contrast advantage calculated as log_2_(Δ*S*_UBG_/Δ*S*_UBR_); *Lower triangle*: achromatic contrast advantage calculated as log_2_(Δ*L*_G_/Δ*L*_R_). Positive values (*blue*) indicate stronger contrast in the dorsal system, negative values (*red*) in the ventral system. **(E)** Achromatic contrasts (Δ*L*) in JND units predicted for dorsal G (*left*) and ventral R (*right*) input. Vegetative organs (*circles*); flowers (*stars*), wing surfaces (*triangles*), a cluster of objects better resolvable with ventral R input (*sky ellipses & line*). **(F)** *Apodemia mormo* in natural habitat. **(G)** Inflorescences of *E. fasciculatum*. See also SI Appendix, **Figs. S6, S8**.

The relative performance of the dorsal and ventral chromatic systems (UBG, UBR) was then quantified using a binary logarithm of the chromatic contrast ratio, log_2_ (Δ*S*_UBG_ / Δ*S*_UBR_) and achromatic contrast ratio, log_2_ (Δ*L*_G_ / Δ*L*_R_). Positive (*blue*) and negative (*red*) log-ratio values indicate better performance of the dorsal and ventral visual system, respectively (**Fig 4D**, SI Appendix, Fig. S8G-J). The ventral chromatic system (UBR) gave higher contrasts than the dorsal chromatic system (UBG) in ∼70% of pairs, particularly in 45 out of 48 wing–plant pairs. Plant–plant pair discrimination advantage was split evenly between the two chromatic systems (ventral system better in 34 of 66 pairs; **Fig. 4D**, *upper matrix,* SI Appendix Fig. S8A), but notably the dorsal chromatic system was better at discriminating the pairs with red stems and red flowers.

MDS mapping of achromatic contrast values between the G and R photoreceptor types (**Fig. 4E**) display variable trends between and within tissue categories, e.g. wing brightness is more discriminable by the G receptors, whereas the luminance of red flowers and stems appear more discriminable by the ventral eye (**Fig. 4E**). Achromatic contrasts of object pairs were usually similar for the dorsal G and ventral R channels (**Fig 4D**, *lower matrix;* SI Appendix Fig. S8B) indicating no clear advantage of either red or green achromatic channels. The highest achromatic contrast in both systems was predicted between red stems and flowers with red tip and pink base. For some object pairs, only one of the two contrasts was detectable; for example, yellow leaf *vs.* ventral hindwing was above threshold only for R channel, and dorsal hindwing *vs.* red flower only for G channel (SI Appendix, Fig S8B). However, unidimensional MDS projections of the achromatic loci (**Fig. 4E**) hint less clustering in the red channel. A concurrent comparison of all four contrast systems indicated that the combined systems of the ventral eye had a discrimination advantage in 54 object pairs, and those of the dorsal eye in 19 out of 120 object pairs (SI Appendix, Fig. S8C-J).

## Discussion

Our study resolves questions first posed almost half a century ago when a rare type of far-red visual pigment with absorbance peak near 600 nm was discovered using photochemistry in the metalmark buttterfly *Apodemia* (15), asking where did this rhodopsin come from, how it is deployed in the eye and what role it may serve in visual perception? First, we show that the far-red pigment is encoded by one member (*LWRh2*) of a tandem duplication of the *LW* opsin gene that predates the radiation of the Riodininae tribes and is retained in all species sampled here. It is therefore potentially shared across the more than 1,000 species of Riodininae, one of the most species-rich butterfly radiations of the Neotropics. Second, the paralogues are deployed in near-complete spatial complementarity: *LWRh1* encodes a rhodopsin with the absorbance peak blue-shifted to 505 nm, that is expressed in photoreceptors R3–8 of the dorsal eye. *LWRh2* encodes a red-shifted rhodopsin with absorbance peak at 600 nm, that is expressed in the cells R3–8 of the equatorial and ventral eye. The eye is thus divided into two trichromatic systems, with a narrow transition band of mixed ommatidia between the two systems. The far-red sensitivity of the ventral system is achieved by the rhodopsin alone, without the filtering pigments that generate red receptors in most other butterflies. We interpret this eye division as a potentially useful adaptation for locating conspecific and patchy foraging targets in desert habitats.

### The age and origin of the duplication

Both paralogues are present in every riodinine tribe sampled, including Mesosemiini, which together with Eurybiini is sister to all other Riodininae (20, 22); the duplication therefore predates the crown radiation of Riodininae. Whether it is older still cannot yet be decided. Synteny favors a duplication on the stem of Riodininae, whereas the ML gene tree places the *Hamearis* copies closer to *LWRh1*, which implies a duplication on the stem of Riodinidae followed by loss of *LWRh2* in the lineage leading to *Hamearis*; however neither topology was rejected by the AU test. *Hamearis lucina*, the only European riodinid, is so far the only nemeobiine sampled. Nemeobiinae also includes the Neotropical genera *Styx* and *Corrachia*, in the same subtribe as *Hamearis* (20, 22), and the Neotropical Euselasiini (*Euselasia, Hades, Methone*), which Espeland et al. (2015) (22) treated as a separate subfamily but Seraphim et al. (2018) (20) placed within Nemeobiinae (Fig. 1B). Genomes from these lineages and from the Old World Abisarina will help determine whether the absence of *LWRh2* is peculiar to *Hamearis* or shared across the subfamily,thereby clarifying the timing of the duplication.

Regardless of the scenario, the duplication is ancient: crown Riodininae is dated to ∼47 Ma (20), and 50-55 Ma (22), whereas crown Emesidini, the tribe containing *Apodemia*, dates to ∼16 Ma (20). Thus even under the younger chronology, the duplication predates diversification of Emesidini by 30 million years. Because Riodininae is centered in the Neotropics, and *Apodemia* and *Calephelis* represent the only two riodinine dispersals into the Nearctic inferred by Espeland et al. (2015) (22), the duplication most probably arose in a Neotropical ancestor, long before *Apodemia* colonized the scrublands of western North America. What is demonstrably ancient, however, is the duplication rather than the extreme tuning. The far-red visual pigment has so far been measured only in two subgenera of *Apodemia*, the nominotypical subgenus (*A. mormo* complex) and Plesioarida (*A. palmerii*) (18, 21). Spectral measurements and tuning-site analyses across Riodininae will show whether 600-nm tuning is as old as the duplication or a later refinement in the Nearctic Apodemia lineage.

### Convergent opsin-based routes in Lycaenidae and Riodinidae vision

These findings complete a comparative picture in the sister families Lycaenidae and Riodinidae, which diverged roughly 96 Mya (22, 34). Recent syntheses emphasize lateral filtering as the main route to red receptors in butterflies (1); however in the sister families Lycaenidae and Riodinidae, red sensitivity evolved through the retention and spectral divergence of distinct opsin duplicates. Lycaenids retained a single LWRh, which is red-shifted in several lineages to λ_max_ 564–571 nm (5, 30), and duplicated the blue opsin, tuning one copy into the green (27–30). Filtering pigments have been found in the ventral R5–8 of *Lycaena rubidus* (28) and *Polyommatus icarus* (29) and may be inferred from the red ommatidia found in the eyeshine of most lycaenids, apart from the subfamily Curetinae (11, 35).

In papilionids, pierids and nymphalids, red receptors are achieved by combining lateral screening pigments with a modest red shift in LW rhodopsin absorbance maximum from presumably ancestral 530 nm to 550∼570 nm, with ommatidial tiering and with electrical inhibition from blue and green receptors. These red receptors usually have relatively narrow sensitivity peaks at 600∼640 nm, a suppressed sensitivity in the UV-blue spectral range and the photoreceptors R3-R9 in the non-screened and screened ommatidia usually employ the same LW rhodopsin (2–4, 12, 17, 36).

Riodinids duplicated their LW opsin independently from papilionidae (37) and some nymphalidae (38), and tuned the absorption peaks of the copies apart, to 505 and 600 nm, respectively, at least in *Apodemia*, achieving far-red sensitivity without filters. The routes taken by Lycaenidae and Riodinidae are accompanied by dorso-ventral regionalization of the novel receptors, blue-opsin-based and sex-specific in *L. rubidus*, LW-based and shared by the sexes in *Apodemia*. The parallel expansion of long-wavelength vision through different opsin genes in the sister families suggests that selection for long-wavelength discrimination has acted repeatedly in the Lycaenidae - Riodinidae clade. Because the duplication of LW opsin gene predates the radiation of the Riodininae, the same machinery is presumably available across one of the most diverse butterfly radiations of the Neotropics; how widely other metalmarks deploy it, in what geographical and ecological context, and with what kind of eye regionalisation maps, remains to be determined.

### Two eyes in one

Beyond spectral diversification, opsin duplication provides opportunities for regulatory divergence and the emergence of functionally distinct retinal domains. The division of the *Apodemia* retina is unusually complete since the dorsal eye has no red receptors and the ventral eye has no green receptors. Blue-shifted green receptors in the dorsal retina are thought to improve the contrast of airborne conspecifics and predators against the sky (39–41), and the relatively high polarization sensitivity of the dorsal G cells is consistent with a sky-viewing role, although its function remains to be tested. Because the transition lies 25–40° above the equator, the red system covers not only the ground but also the horizon and the lower sky; for a perch-and-wait butterfly (26), this is the region where approaching conspecifics are seen against vegetation.

The UV and B receptors showed negative responses in the blue-green and green-red spectrum, respectively, likely due to inter-photoreceptor inhibition by the neighboring cells expressing LW opsins, suggesting a similar function in color-opponent circuitry as previously reported in nymphalids (3, 4). R1 and R2 photoreceptors were not labelled with either *LWRh* mRNA probes, showing that LW opsins are not expressed in R1-2, which has been reported e.g. in *Heliconius* (42). Although the distribution of UV and B photoreceptor types was not specified via mRNA probe labeling, our electrophysiological evidence support a typical UV-B opsin expression pattern in long visual fibre photoreceptors (e.g. 17, 28, 37, 43, 44, 45).

The transition band of ommatidia with *LWRh2* in R3–4, *LWRh1* in R5–8, and few mixed R3-R4 receptors , suggests that the choice between paralogues is made cell by cell under a dorso-ventral gradient, with potential incomplete cell-fate determination for receptors with mixed expression in the transition zone. In *Drosophila*, the *Iroquois* complex specifies dorsal ommatidia and can induce rhodopsin co-expression (46), and in butterflies *spineless* controls the choice among photoreceptor fates (1, 47). The zoning of *Apodemia* retina offers a potential test of how such regulators are deployed along the dorso-ventral axis, although whether the transitional ommatidial type contributes a fourth spectral channel is unknown. A dorso-ventral division of opsin expression also occurs in *L. rubidus*, but there it involves the duplicated blue opsins and differs between the sexes (28); in *Apodemia* we found no sexual dimorphism in expression.

### The costs and benefits of red vision without filters

The red ventral eyeshine of many butterflies investigated to date is colored by lateral screening pigments (48, 49). In *Apodemia*, the dark-adapted eyeshine is broadband, the spectral sensitivity of the ventral red cells are explained by a single rhodopsin template, and the red eyeshine of the light-adapted eye can be explained by the tapetal reflectance together with a high fraction of the 510-nm metarhodopsin. Without filters, the 600-nm receptor of *Apodemia* keeps the broad sensitivity band of its rhodopsin, including a substantial β-peak, and retains about 10% of its peak sensitivity at 700 nm (SI Appendix, Fig. S9). Compared with the narrow-band, filtered red receptors of pierids (12, 49, 50), it offers greater absolute sensitivity of diffuse plant reflections beyond the red edge at of increased vegetation reflectance (680-730 nm), which are due to the increased scattering in the range where chlorophyll absorption becomes negligible; Fig. 4A), and possibly enables detection of specular wing reflections in the far red range (SI Appendix, Fig. S10).

In parallel, the ventral eye lacks green receptors, and its broadband red receptors form color-opponent pairs with blue receptors, which showed inhibitory responses in the green–red range. To our knowledge such blue–red opponency has not been reported in other insects, although our evidence rests on few recorded blue cells. The separation of the blue and red peaks is likely too wide for fine color discrimination in the green-red wavelength range. In addition, red-shifted rhodopsins are expected to be thermally noisier. Using a vertebrate model (51), we estimate on the order of 1–25 thermal events per second for an *Apodemia* red receptor (SI Appendix, Fig. S9), probably unimportant in bright daylight but potentially limiting in dim light, which may help to explain why filtering is the more common solution in butterflies and why moths, with their superposition eyes adapted to low photon levels, do not seem to use rhodopsins absorbing beyond about 560 nm (52). Red receptors peaking at 625–635 nm most likely without lateral screening pigments occur in *Pygopleurus*, a pollinator glaphyrid beetle (53). Intrinsically red-shifted rhodopsins are otherwise rare, having been reported thus far only in species active in bright light conditions such as in a dragonfly (54) and a mantis shrimp stomatopod (55).

### Functional implications of retinal regionalization

Attempts to link red receptors to consistent ecological pressures or visual tasks across insects have led to variable predicted associations (6, 56–59). Red color vision employing lateral filtering pigments has been behaviorally shown in *Heliconius erato, Danaus plexippus* and *Pieris rapae* (44, 60, 61). In *Apodemia*, high sensitivity reaching beyond the red edge of increased plant reflectance could also allow the ventral eye to detect variation in leaf water status and nitrogen content, and see the difference between dry red stems and fresh tissues, potentially helping females to assess host condition, as the red receptors are thought to do in *Papilio* (62) and *Colias* (61).

Our consideration of the *Apodemia* visual system combined wing spectra from *A. mormo*, visual receptor sensitivity from female *A. virgulti*, and plant spectra from *E. fasciculatum*, under the assumption that the combined system is a good approximation for all *Apodemia* species living in the north American scrub. Their divided compound eye offers a concrete, testable functional hypothesis for color vision models, suggesting that the ventral system enhances the chromatic separation of wings from plants. Whereas the dorsal system is able to separate some plant objects better, its plausible use is to detect objects against the sky. The predicted JND values provide a basis for behavioral tests of color discrimination (44, 63) and oviposition choice (62). Behavioral decisions additionally depend on the animal’s internal state, olfactory cues (64) and on visual context, including illumination, viewing distance and backgrounds. To that end, the set of object spectra used in the construction of color vision models could be expanded with sky, soil and non-host plant spectra, and additional illuminants for shady and sunlit environments.

## Conclusion

The compound eye of *Apodemia* encompasses two distinct systems for color vision. The dorsal retina pairs UV and blue receptors with blue-shifted green rhodopsin, a common specialization thought to facilitate the detection of conspecifics and predators against the sky. In the equatorial and ventral retina, green receptors are entirely replaced by unfiltered red receptors expressing a visual pigment with peak absorbance at 600 nm. These receptors extend spectral sensitivity beyond the vegetation red edge without the loss of absolute sensitivity associated with screening pigments.

The acquisition of red sensitivity within a system comprising three spectral receptor classes illustrates how the range of color vision can be extended without increasing its dimensionality. The apparent rarity of unfiltered red receptors among butterflies raises questions about the biophysical, developmental, and information-theoretical constraints on the evolution of long-wavelength sensitivity.The ancient opsin duplication underlying this retinal organization illustrates how spectral and regulatory divergence of gene duplicates can generate functionally distinct sensory domains. Given the early origin of this duplication in Riodinidae, how widely these paralogs have been retained and how their expression and spectral properties have diversified across this species-rich radiation remain open questions.

## Materials and Methods

### Specimens and species identification

Because species boundaries within the *A. mormo* complex are debated and wing characters alone can mislead identification (24, 25), specimens were assigned to species by collection locality within the documented ranges of each species (23), and the three *A. virgulti* females used for intracellular recording were additionally identified by *COI* barcoding and sexed by W-chromosome genotyping (SI Appendix, Tables S6 and S7). Table S6 also lists the species, sex, locality and date of every specimen contributing to each dataset. Spectroscopic and pupillometric measurements were made by G.D.B. between 1976 and 1988 on *A. virgulti* and one *A. deserti* (formerly *A. mejicanus deserti*), and broadband spectroscopy in 2024 on *A. virgulti*; *in situ* hybridization and wing reflectance used *A. mormo* from Washington; intracellular recordings used *A. virgulti* collected in 2024. Where more than one species was examined with the same method (eyeshine; photochemistry), results were concordant, and we therefore treat these species as sharing a common long-wavelength visual system; results are nevertheless attributed to species throughout. Field collection and export of Ecuadorian riodinids were authorized under permit MAAE-DBI-CM-2021-0208.

### Genomics, transcriptomics and phylogenetics

*LWRh* loci were characterized in the reference genome assemblies of *A. virgulti* (65) and *H. lucina* (66) using *A. mormo LW* opsin cDNAs (GenBank AY587907, AY587908 (5)) as references. Partial *LWRh1* and *LWRh2* sequences (TM2 and TM5) were obtained by PCR and Sanger sequencing from the three *A. virgulti* females used for electrophysiology. Field-collected Ecuadorian riodinid specimens were identified by *COI* barcoding against the voucher database of Espeland et al. (2015) (22). Eye transcriptomes from representatives of eight species (SI Appendix, Table S2) were sequenced on an Illumina NovaSeq 6000 and assembled de novo using Trinity. Full-length opsin transcripts were retrieved following annotation with Trinotate. An *LW* opsin gene tree was inferred by maximum likelihood from 1,170 aligned nucleotide positions under GTR+G+I in MEGA12 (31), with 1000 bootstrap replicates. A 1,000 ultrafast bootstrap analysis (SH-aLRT) (67) was also conducted with amino-acid and codon-partitioned models (68) to test for alternative placement of the *Hamearis* clade. Synteny was assessed by assigning conserved single-copy orthologues on the *LW*-bearing chromosomes to Merian elements (compleasm and busco_painter) (SI Appendix).

### *In situ* hybridization

Eyes of three male and three female *A. mormo* were fixed, cryosectioned (10 µm) and hybridized with DIG-labelled *LWRh1* and FITC-labelled *LWRh2* cRNA probes, detected by tyramide amplification with Cy3 and Cy5, respectively (SI Appendix).

### Optical measurements

Eyeshine, photochemistry and pupil responses were measured in living butterflies by epi-illumination microscopy, exploiting the tapetal reflection of each ommatidium (10, 11). Absorbance difference spectra of the red rhodopsin and its metarhodopsin were measured with a broadband system (white LED and diode-array spectrometer (33)) and with a low-light scanning system (monochromator and photon-counting photomultiplier (69, 70). Pupil action spectra were obtained from the threshold intensities of monochromatic flashes; the dorsal green receptors were isolated by selective adaptation with yellow (>550 nm) monitoring light (SI Appendix, Fig. S4).

### Electrophysiology

Spectral and polarization sensitivities were recorded intracellularly with sharp microelectrodes in three *A. virgulti* females, as described previously (42), using iso-quantal flashes from 300 to 700 nm in 5-nm steps and intensity–response series at the peak wavelength.

### Template fitting

Sensitivity and absorbance spectra were fitted with visual pigment templates (71). Absorbance difference spectra were fitted with linear combinations of rhodopsin and metarhodopsin templates (33); compound pupil spectra were fitted with four templates constrained to 360, 455, 505 and 600 nm; and transition-band cells with two α-peak templates and a shared β-peak template.

### Visual modelling

Chromatic and achromatic contrasts were calculated with the receptor-noise-limited model (72) in the R package pavo (73), using reflectance spectra of four *A. mormo* wing surfaces from four individuals, as well as twelve categories of *E. fasciculatum* flowers, leaves and stems, resampled to 1 nm over 300–760 nm range.

Receptor sensitivities were the template fits to the *A. virgulti* recordings, and Weber fractions were derived from intensity–response recordings at 50–75% of the maximal response (UV 0.138, B 0.123, G 0.045, R 0.040; SI Appendix, Fig. S7 and Table S5). Receptor ratios were set to 1 UV : 1 B : 6 LW (G dorsally, R ventrally) per ommatidium, illumination to CIE D65, and achromatic contrast was computed for the G and R channels. ChatGPT helped to generate and streamline the R code that ran the receptor noise-limited contrast model. The relative performance of the two systems was expressed as log_2_(ΔS_UBG_/ΔS_UBR_) and log_2_(ΔL_G_/ΔL_R_).

## Author Contributions

Designed research (GDB, GB, ADB, MAL, NEP), Performed research (GDB, JSS, DL, ES, AMR, SMP, KP, PP, GB, ADB, MAL), Data curation (GDB, JSS, DL, PP, GB, ADB, MAL), Analysed data (JSS, DL, ES, SMP, KP, JML, PP, GB, ADB, MAL), Resources (NEP, AGFF, JML, MI, ADB), Software (DL, JML, PP), Visualization (JSS, DL, PP, GB, ADB, MAL), Supervision (JSS, GB, ADB, MAL), Wrote the paper (JSS, DL, NEP, PP, GB, ADB, MAL), Project administration (GB, NEP, ADB, MAL), Funding acquisition (GDB, MI, NEP, GB, ADB, MAL).

## Acknowledgments

We are grateful to Mike Huben and Euclidez Aldaz for coordinating the field sample collection in Ecuador, and to the Harvard Museum of Comparative Zoology, in particular Crystal Maier, for helpful assistance. We thank Richard Rabideau Childers for stimulating discussions early in the project, Doug Mullins for collecting *Apodemia* (*Neoapodemia*) *zela*, Gordon Pratt for help with locating, identifying and sending live *Apodemia* specimens over the years, and Michael Bok for the photograph of *A. mormo* wing scales. We thank the National Genomics Infrastructure at SciLifeLab (Stockholm) for sequencing, Carina Rasmussen for technical laboratory support and histology, and Ola Gustavsson for support with microscopy infrastructure. We thank Almut Kelber, Caitlin Lebar, Peter Hegemann, Jon Pelham, Robert Michael Pyle, Doekele Stavenga, Rüdiger Wehner, Bodo Wilts and Nanfang Yu for their valuable feedback on an earlier version of the manuscript. This work was supported by the National Science Foundation (BNS-8708471) and the National Eye Institute (RCDA Grant EY48274 and Grants EY00785 and EY01140) to G.D.B.; by AFOSR (Grant No. FA8655-23-1-7049) and ARIS (P3-0333) to G.B. and M.I.; by the Human Frontier Science Program (Grant No. RGP005/2023, https://doi.org/10.52044/HFSP.RGP0052023.pc.gr.168591 to A.D.B. and G.B.; by the National Science Foundation (DEB-2526986) to A.D.B.; by the National Science Foundation (DEB-1541560) to N.E.P and by the Swedish Research Council (VR 2020-0507), Stiftelsen Lars Hiertas Minne, the Royal Physiographic Society of Lund, the Crafoord Foundation (#20210896) and the F.R.S.-FNRS (MIS F.6002.24) to M.A.L.

## References

1. W. Lu, M. R. Kronforst, Cellular innovations and diversity in the lepidopteran compound eye. Journal of Comparative Physiology A 212, 223–242 (2026).

2. K. Arikawa, The eyes and vision of butterflies. J Physiol 595, 5457–5464 (2017).

3. G. Belušič, M. Ilić, A. Meglič, P. Pirih, Red-green opponency in the long visual fibre photoreceptors of brushfoot butterflies (Nymphalidae). Proc Biol Sci 288, 20211560 (2021).

4. P. Pirih, M. Ilić, A. Meglič, G. Belušič, Opponent processing in the retinal mosaic of nymphalid butterflies. Philosophical Transactions of the Royal Society B: Biological Sciences 377, 20210275 (2022).

5. F. Frentiu, G. Bernard, M. Sison-Mangus, A. Van Zandt Brower, A. Briscoe, Gene Duplication Is an Evolutionary Mechanism for Expanding Spectral Diversity in the Long-Wavelength Photopigments of Butterflies. Mol Biol Evol 24, 2016–2028 (2007).

6. Y. Sondhi, E. Ellis, S. Bybee, J. Theobald, A. Kawahara, Light environment drives evolution of color vision genes in butterflies and moths. Commun Biol 4, 177 (2021).

7. P. O. Mulhair, L. Crowley, D. H. Boyes, O. T. Lewis, P. W. H. Holland, Opsin Gene Duplication in Lepidoptera: Retrotransposition, Sex Linkage, and Gene Expression. Molecular Biology and Evolution 40 (2023).

8. D. G. Stavenga, K. Arikawa, Evolution of color and vision of butterflies. Arthropod Struct Dev 35, 307–318 (2006).

9. W. C. Smith, T. H. Goldsmith, Phyletic aspects of the distribution of 3-hydroxyretinal in the class Insecta. J Mol Evol 30, 72–84 (1990).

10. W. H. Miller, G. D. Bernard, Butterfly glow. Journal of Ultrastructure Research 24, 286–294 (1968).

11. D. G. Stavenga, M. Kinoshita, E. C. Yang, K. Arikawa, Retinal regionalization and heterogeneity of butterfly eyes. Naturwissenschaften 88, 477–481 (2001).

12. A. Blake, P. Pirih, X. D. Qiu, K. Arikawa, Compound eyes of the small white butterfly *Pieris rapae* have three distinct classes of red photoreceptors. J Comp Phys A 205, 553–565 (2019).

13. M. Ilić et al., Simple and complex, sexually dimorphic retinal mosaic of fritillary butterflies. Philos Trans R Soc Lond B Biol Sci 377, 20210276 (2022).

14. R. A. R. Childers et al., A hypothesis for robust polarization vision: an example from the Australian imperial blue butterfly, *Jalmenus evagoras*. Journal of Experimental Biology 226, jeb244515 (2023).

15. G. Bernard, Red-absorbing Visual Pigment of Butterflies. Science 203, 1125–1127 (1979).

16. G. Bernard, J. Douglass, T. Goldsmith, Far-red sensitive visual pigment of a metalmark butterfly. Investigative Ophthalmology 29, 350 (1988).

17. A. D. Briscoe, Reconstructing the ancestral butterfly eye: focus on the opsins. J Exp Biol 211, 1805–1813 (2008).

18. G. Pratt, J. Emmel, G. D. Bernard, The Buckwheat Metalmarks. Am Butterflies 19, 4–31 (2011).

19. S. L. Schmidt et al., Illuminating the molecular basis of human daylight vision. Science 392, eadz3624 (2026).

20. N. Seraphim et al., Molecular phylogeny and higher systematics of the metalmark butterflies (Lepidoptera: Riodinidae). Systematic Entomology 43, 407–425 (2018).

21. J. Zhang, J. Shen, Q. Cong, N. Grishin, Genomic analysis of the tribe Emesidini (Lepidoptera:Riodinidae). Zootaxa 4668, 475–488 (2019).

22. M. Espeland et al., Ancient Neotropical origin and recent recolonisation: Phylogeny, biogeography and diversification of the Riodinidae (Lepidoptera: Papilionoidea). Mol Phyl Evol 93, 296–306 (2015).

23. J. Zhang, Q. Cong, J. Shen, L. Song, N. V. Grishin (2026) A Taxonomic Overview of the Apodemia mormo Complex from a Genomic Perspective. in The taxonomist report of the international lepidoptera survey, pp 1–60.

24. B. Proshek et al., Genetic evaluation of the evolutionary distinctness of a federally endangered butterfly, Lange’s Metalmark. BMC Evolutionary Biology 15, 73 (2015).

25. J. Dupuis et al., Genomic data indicate ubiquitous evolutionary distinctiveness among populations of California metalmark butterflies. Conservation Genetics 19, 1097–1108 (2018).

26. J. A. Scott, *The Butterflies of North America: A Natural History and Field Guide* (Standford University Press, Standford, California, 1986), pp. 667.

27. G. Bernard, C. Remington, Color vision in *Lycaena* butterflies: spectral tuning of receptor arrays in relation to behavioral ecology. Proc Nat Acad Sci USA 88, 2783–2787 (1991).

28. M. P. Sison-Mangus, G. D. Bernard, J. Lampel, A. D. Briscoe, Beauty in the eye of the beholder: the two blue opsins of lycaenid butterflies and the opsin gene-driven evolution of sexually dimorphic eyes. J Exp Biol 209, 3079–3090 (2006).

29. M. P. Sison-Mangus, A. D. Briscoe, G. Zaccardi, H. Knüttel, A. Kelber, The lycaenid butterfly *Polyommatus icarus* uses a duplicated blue opsin to see green. Journal of Experimental Biology 211, 361 (2008).

30. M. A. Liénard et al., The evolution of red color vision is linked to coordinated rhodopsin tuning in lycaenid butterflies. Proc. Natl. Acad. Sci. U.S.A. 118 e2008986118 (2021).

31. S. Kumar et al., MEGA12: Molecular Evolutionary Genetic Analysis Version 12 for Adaptive and Green Computing. Molecular Biology and Evolution 41, msae263 (2024).

32. M. Trujano-Ortega et al., Two new genera of metalmark butterflies of North and Central America (Lepidoptera, Riodinidae). Zookeys 10.3897/zookeys.729.20179, 61–85 (2018).

33. P. Pirih, Reflection Spectroscopy of Bistable Visual Pigments in Living Butterflies. Applied Spectroscopy 10.1177/00037028261481892, 00037028261481892 (2026).

34. A. Y. Kawahara et al., A global phylogeny of butterflies reveals their evolutionary history, ancestral hosts and biogeographic origins. Nature Ecology & Evolution 7, 903–913 (2023).

35. D. G. Stavenga, Reflections on colourful ommatidia of butterfly eyes. Journal of Experimental Biology 205, 1077–1085 (2002).

36. P.-J. Chen, G. Belušič, K. Arikawa, Chromatic information processing in the first optic ganglion of the butterfly *Papilio xuthus*. Journal of Comparative Physiology A 206, 199–216 (2020).

37. K. Arikawa, Spectral organization of the eye of a butterfly, *Papilio*. J Comp Physiol 189, 791–800 (2003).

38. J. Ledamoisel et al., Coordinated evolution of opsin genes in iridescent blue butterfly species diversified within tropical forest habitats. bioRxiv 10.1101/2025.06.13.659549 (2026).

39. T. Labhart, D. E. Nilsson, The dorsal eye of the dragonfly *Sympetrum*: specializations for prey detection against the blue sky. J Comp Phys A 176, 437–453 (1995).

40. G. Belušič, P. Pirih, D. G. Stavenga, A cute and highly contrast-sensitive superposition eye – the diurnal owlfly *Libelloides macaronius*. Journal of Experimental Biology 216, 2081–2088 (2013).

41. Y. Qiu et al., Natural environment statistics in the upper and lower visual field are reflected in mouse retinal specializations. Curr Biol 31, 3233–3247.e3236 (2021).

42. A. Dang et al., Graded opsin co-expression along the butterfly retina fine tunes the spectral sensitivity of a colour-opponent cell across the visual field. J Comp Physiol A Neuroethol Sens Neural Behav Physiol 212, 245–258 (2026).

43. A. Briscoe, G. D. Bernard, A. Szeto, L. Nagy, R. White, Not all butterfly eyes are created equal: Rhodopsin absorption spectra, molecular identification, and localization of ultraviolet-, blue-, and green-sensitive rhodopsin-encoding mRNAs in the retina of *Vanessa cardui*. J Comp Neurol 458, 334–349 (2003).

44. G. Zaccardi, A. Kelber, M. P. Sison-Mangus, A. D. Briscoe, Color discrimination in the red range with only one long-wavelength sensitive opsin. J Exp Biol 209, 1944–1955 (2006).

45. F. Frentiu et al., Clines in butterflies suggest novel roles for insect photopigments. Mol Biol Evol 32, 368–379 (2014).

46. E. O. Mazzoni et al., Iroquois Complex Genes Induce Co-Expression of rhodopsins in *Drosophila*. PLOS Biology 6, e97 (2008).

47. M. Perry et al., Molecular logic behind the three-way stochastic choices that expand butterfly colour vision. Nature 535, 280–284 (2016).

48. X. Qiu, K. Arikawa, The photoreceptor localization confirms the spectral heterogeneity of ommatidia in the male small white butterfly, Pieris rapae crucivora. Journal of Comparative Physiology A 189, 81–88 (2003).

49. Y. Ogawa, M. Kinoshita, D. G. Stavenga, K. Arikawa, Sex-specific retinal pigmentation results in sexually dimorphic long-wavelength-sensitive photoreceptors in the Eastern Pale Clouded Yellow butterfly, *Colias erate*. J Exp Biol 216, 1916–1923 (2013).

50. D. Stavenga, K. Arikawa, Photoreceptor spectral sensitivities of the Small White butterfly *Pieris rapae crucivora* interpreted with optical modeling. Journal of Comparative Physiology A 197, 373–385 (2011).

51. D.-G. Luo, W. W. S. Yue, P. Ala-Laurila, K.-W. Yau, Activation of Visual Pigments by Light and Heat. *Science (New York*, N.Y.) 332, 1307–1312 (2011).

52. H. Langer, B. Hamann, C. C. Meinecke, Tetrachromatic visual system in the moth *Spodoptera exempta* (Insecta: Noctuidae). Journal of Comparative Physiology A 129, 235–239 (1979).

53. G. Belušič et al., Remarkable red colour vision in two Mediterranean beetle pollinators. Journal of Experimental Biology 228 (2025).

54. R. Sato, A. Terakita, M. Koyanagi, Dragonfly red opsins share a common tuning mechanism with mammalian red opsins and further enhancement of near-infrared sensitivity. Cellular and Molecular Life Sciences 83, 66 (2026).

55. C. Brouillon et al., Spectral tuning and signaling of diverse and far red–sensitive rhodopsins in mantis shrimp eyes. Science Advances 12, eaef5666 (2026).

56. A. D. Briscoe, L. Chittka, The evolution of color vision in insects. Ann Rev Entomol 46, 471–510 (2001).

57. C. van der Kooi, D. Stavenga, K. Arikawa, G. Belusic, A. Kelber, Evolution of insect colour vision – from spectral sensitivity to visual ecology. Annual Review of Entomology 66, 435–461 (2021).

58. L.-Y. Wang, D. Stuart-Fox, G. Walker, N. W. Roberts, A. M. Franklin, Insect visual sensitivity to long wavelengths enhances colour contrast of insects against vegetation. Scientific Reports 12, 982 (2022).

59. B. M. Margetts, D. Stuart-Fox, A. M. Franklin, Red vision in animals is broadly associated with lighting environment but not types of visual task. Ecol Evol 14, e10899 (2024).

60. D. Blackiston, A. D. Briscoe, M. R. Weiss, Color vision and learning in the monarch butterfly, Danaus plexippus (Nymphalidae). J Exp Biol 214, 509–520 (2011).

61. K. Arikawa, Y. Nakatani, H. Koshitaka, M. Kinoshita, Foraging Small White Butterflies, *Pieris rapae*, Search Flowers Using Color Vision. Frontiers in Ecology and Evolution Volume 9–2021 (2021).

62. A. Kelber, Ovipositing butterflies use a red receptor to see green. J Exp Biol 202, 2619–2630 (1999).

63. H. Koshitaka, M. Kinoshita, M. Vorobyev, K. Arikawa, Tetrachromacy in a butterfly that has eight varieties of spectral receptors. Proc Biol Sci 275, 947–954 (2008).

64. M. Yoshida, Y. Itoh, H. Ômura, K. Arikawa, M. Kinoshita, Plant scents modify innate colour preference in foraging swallowtail butterflies. Biology Letters 11, 20150390 (2015).

65. J. Sanchez-Soriano, A. Briscoe, Distinct transposable elements shape genomic architecture at the extremes of butterfly genome size. Manuscript.

66. C. J. Wright et al., Project Psyche: reference genomes for all Lepidoptera in Europe. Trends in Ecology & Evolution 40, 1234–1250 (2025).

67. D. Hoang, O. Chernomor, A. von Haeseler, B. Minh, L. Vinh, UFBoot2: Improving the Ultrafast Bootstrap Approximation. Mol Biol Evol 35, 518–522 (2018).

68. H. Shimodaira, An approximately unbiased test of phylogenetic tree selection. Systematic Biology 51, 492–508 (2002).

69. G. D. Bernard, “Noninvasive optical techniques for probing insect photoreceptors” in Biomembranes Part H: Visual pigments and purple membranes I, Methods in Enzymology, P. L, Ed. (Academic Press, New York, 1982), vol. 81, pp. 752–759.

70. G. D. Bernard, Bleaching of rhabdoms in eyes of intact butterflies. Science 219, 69–71 (1983).

71. V. Govardovskii, N. Fyhrquist, T. Reuter, D. Kuzmin, K. Donner, In search of the visual pigment template. Visual Neurosciences 17, 509–528 (2000).

72. Vorobyev M, D. Osorio, Receptor noise as a determinant of colour thresholds. Proc R Soc Lond B Biol Sci 265, 351–358 (1998).

73. R. Maia, H. Gruson, J. A. Endler, T. E. White, pavo 2: New tools for the spectral and spatial analysis of colour in r. Methods in Ecology and Evolution 10, 1097–1107 (2019).

