## Supplementary information for "An ancient opsin duplication gives riodinid butterflies filter-free far-red vision in a divided eye"

Correspondence to Primož Pirih (primoz.pirih@plus.ac.at), Gregor Belušič Gregor.Belusic@bf.uni-lj.si, Adriana D. Briscoe (abriscoe@uci.edu), Marjorie A. Liénard (Marjorie.Lienard@uliege.be)


#### This PDF file includes:


**Supporting text: Natural history background**

**Supporting methods and results:**

- Molecular biology and histology
- Electrophysiology and visual template fitting
- Spectroscopy and optophysiology (Fig. S4)
- Rhodopsin sensitivity and thermal noise (Fig. S9)
- Reflectance measurements from wings and scales (Figs. S6, S10)
- Visual modeling (Figs. S7, S8)

**Figures S1 to S10**

- Fig. S1. ML phylogeny and Merian element analysis
- Fig. S2. Alignment of transmembrane domains TM2 and TM5
- Fig. S3. Colocalization in the transition zone
- Fig. S4. Pupil and ERG compound sensitivity spectra
- Fig. S5. Intracellular spectral sensitivity from photoreceptors and LMCs
- Fig. S6. Characterization of single scales (with results and methods)
- Fig. S7. Intensity–response functions and membrane voltage noise
- Fig. S8. Dorsal and ventral, chromatic and achromatic systems
- Fig. S9. Thermal noise of rhodopsin (with theory)
- Fig. S10. Diffuse and specular reflections from wings (with results and methods)

**Tables S1 to S7**

- Table S1. Summary of *Apodemia* host plant literature
- Table S2. Riodinid species used for *COI* barcoding, eye RNA-seq, and opsin phylogenetic reconstruction
- Table S3. Govardovski template parameters for LWRh2 pigment
- Table S4. Wing and plant categories used in the contrast models
- Table S5. Weber fractions and noise-to-signal ratios
- Table S6. *Apodemia* species, specimens and collection data
- Table S7. Primers used to amplify *COI* and transmembrane domains TM2 and TM5

Legends for Datasets S1 to S4

SI References


#### Other supporting materials for this manuscript include the following:

Datasets S1 to S4

### Supporting Information Text

#### Natural history background

The genus *Apodemia* C. & R. Felder (1865) is the northernmost radiation of the tribe Emesidini Seraphim, Freitas & Kaminski, 2018 (Riodinidae: Riodininae), a lineage recognized before it was formally named the "*Emesis–Apodemia* group" (1-3), and one of only two riodinid lineages to have colonized the Nearctic from the family's Neotropical center of diversity (1). Molecular analyses divide *Apodemia* into three groups, treated either as the subgenera *Apodemia*, *Plesioarida* and *Neoapodemia* (3) or as separate genera (4); under either treatment, *zela*, long placed in *Emesis*, belongs with *Neoapodemia*. The Mormon metalmark complex falls within the nominotypical group. A recent genomic revision recognizes eight species (*A. mormo*, *A. virgulti*, *A. mejicanus*, *A. duryi*, *A. deserti*, *A. pueblo*, *A. maxima* and the newly described *A. apache*) that differ subtly in wing pattern and in the eye color of live individuals (5). Species limits nevertheless remain debated: genome-wide data reveal deep divergence among populations, including between *A. mormo* in central-northern California and *A. virgulti* in southern California, and show that the dorsal wing characters traditionally used for identification are unreliable (6, 7) The complex, which includes the federally endangered Lange's metalmark (*A. mormo langei*), ranges from southwestern Canada to western Mexico, where adults form small, sedentary populations in semi-arid scrub and larvae feed largely on buckwheats (*Eriogonum* spp.; **Table S1**). *Eriogonum fasciculatum* is the primary host plant of *A. virgulti*, whereas *A. mormo* larvae use a broader range of *Eriogonum* species, including *E. fasciculatum*, *E. wrightii* and *E. umbellatum* (8-11) buckwheat and rabbitbrush (*Chrysothamnus* spp.) also serve as nectar sources for adults. Males appear to use a perch-and-wait mating strategy, staying near host plants rather than patrolling for mates (12).

### Supplementary methods

#### Molecular biology and histology

##### Study system

Sampling locations for all *Apodemia* species and specimens used in this study are listed in **Table S6**.

##### Merian element analysis for LW opsins

We extracted the chromosomes of *Apodemia virgulti* and *Hamearis lucina* from each assembly containing *LW* opsins: scaffold_2 from *A. virgulti* (*LWRh1* and *LWRh2*) and chromosomes OZ463326.1 and OZ463327.1 from *H. lucina* genome (Accession number: GCA_982551735.1, *LWRhA* (*LW1.1)* and the *LWRhB/LWRhC (LW1.2/LW1.3)* tandem duplication, respectively) (13). We identified single-copy, conserved orthologs on each chromosome using the software package Compleasm (14) (v0.2.6, lepidoptera_odb10 lineage), then assigned each ortholog to its corresponding Merian element using busco_painter (15).

##### Genomic and genotyping analyses of long-wavelength opsins

Three adult *Apodemia virgulti* females (**Table S6**) used in electrophysiological recordings of their photoreceptor cells (see electrophysiology section) were preserved in 75% EtOH. Genomic DNA was extracted from abdominal tissue using the NEB Genomic DNA Purification Kit (New England Biolabs, Ipswich, MA) with an extended lysis of 90 minutes. *Apodemia mormo* long-wavelength opsin cDNAs (GenBank: LWRh1, AY587907; LWRh2, AY587908) were used as references to characterize the intron-exon boundaries and genomic coordinates of homologous loci in *A. virgulti* (Riodinidae: Riodininae) and *Hamearis lucina* (Riodinidae: Nemeobiinae) reference genome assemblies (16-18). These genomic coordinates guided primer design for transmembrane domains TM2 and TM5 within LWRh1/2 using Primer3 (19) in Geneious Prime (version 2025.0.2) (20) (**Table S7**). PCR reactions for all three *Apodemia* specimens were performed in 25 µL volumes using NEB Taq2x DNA Polymerase and consisted of 95 °C for 30 s, 30 cycles of (95 °C for 30 s, annealing temperature (supplementary material, table S3) for 30 s, and 68 °C for 1 min), 68 °C for 5 min, 4 °C hold. PCR products were verified by gel electrophoresis, and Sanger sequenced (Retrogen, San Diego, CA and GeneWiz, San Diego, CA). *LWRh* sequences of *A. virgulti* and *H. lucina* are available in supplementary material, **Dataset S1**.

##### *COI* barcoding and eye cDNA library preparation

Riodinid eye tissue samples from Ecuador were preserved into RNAlater medium (Qiagen) and used for RNA extraction following procedures in the Monarch Total RNA isolation kit (NEB), including a *DNaseI* purification step. Total RNA quality was verified on a BioAnalyzer 2100 expert (Agilent Technologies), resulting in high-quality RNA from eight field-collected riodinid species, in addition to *A. mormo* and *A. (Neoapodemia) zela* (**Table S2**).

For *COI* (*cytochrome c oxidase subunit I*) barcoding, cDNA was synthesized using the GoScript Reverse Transcription System (Promega), followed by PCR amplification of overlapping *COI* fragments following the protocol described in (1) (**Table S7**). Following DNA electrophoresis, PCR samples with expected DNA bands were purified with Exo-Sap (NEB) and sequenced using Big Dye Terminator (Applied Biosystems). DNA sequences were analyzed in Geneious, and curated *COI* sequences were compared to the Voucher Database in (1) for species identification. Species identified with above 98% nucleotide sequence identity were selected to profile eye transcriptomes (**Dataset S2**).

For RNA-sequencing and *LWRh* opsin mRNA profiling, long-read paired-end cDNA libraries were synthesized from 250 ng RNA following the protocol in the NEBNext Ultra II Directional RNA Library Prep kit for Illumina (NEB), including SPRISELECT mRNA purification beads (Beckman Coulter), a selected average size of 500 bp for fragmentation, and Illumina adapters. Individual library quality was analyzed using a BioAnalyser, as well as quantitative PCR. A multiplexed pooled library was sequenced on an Illumina NovaSeq6000 equipped with a S4 flow (NovaSeq Control Software 1.8.0/RTA v3.4.4, SciLifeLab, Stockholm, Sweden) with ~100M read pairs/sample. Following pre-assembly filtering, de novo assemblies of the pre-processed paired-end reads were performed using Trinity v2.14.0 (21) Assembly completeness was assessed with BUSCO v3.0.2 (22). We applied the pipeline implemented in Trinotate v3.2.1 (23) to predict candidate protein coding regions within transcript sequences using TransDecoder v5.5.0 (available for download at https://github.com/TransDecoder/TransDecoder) and to generate a functional annotation of the transcriptome data. We retrieved full-length candidate opsin transcripts from each species’ resulting annotation table.

#### GenBank accession numbers

*Apodemia mormo* (*LWRh1*, Acc. nr. AY587907; *LWRh2*, AY587908; marked with an asterisk), *Bicyclus anynana* (AY918895), *Calephelis nemesis* (GCA_002245505), *C. virginiensis* (GCA_002245475.1), *Colias erate* (AB467311), *Danaus plexippus* (AY605545), *Eumaeus atala* (MN831883), *Hamearis lucina* (GCA_982551735.1), *Heliconius erato* (AY918907), *Limenitis arthemis astyanax* (DQ212962), *Lycaena* (*Tharsalea*) *rubidus* (AY587901), *Manduca sexta* (L78080), *Morpho helenor* (*LW1Rh*, *LW2Rh* and *LW3Rh* extracted from ERZ14213098), *Papilio glaucus* (*PglRh1*, AF077189; *PglRh2*, AF077190; *PglRh3*, AF067080), *Papilio xuthus* (*PxRh1*, AB007423; *PxRh2*, AB007424; *PxRh3*, AB007425), *Pieris rapae* (AB188567), *Polyommatus icarus* (EU088114) and *Vanessa cardui* (AF385333). Newly sequenced riodinid taxa (*Ancyluris meliboeus eudaemon*, *Apodemia mormo*, *A.* (*Neoapodemia*) *zela*, *Chorinea* sp., *Detritivora* sp., *Hyphilaria nicia*, *Mesene phareus*, *Napaea* (*Cremna*) *actoris* and *Thisbe irenea*) have been deposited in GenBank with accession numbers PZ938644–PZ938661.

#### Histology

For light microscopy, isolated eyes from live *Apodemia mormo* were fixed in 300 uL of 2% Paraformaldehyde (PFA) in 0.1 M sodium cacodylate buffer (CB) pH 7.7 for 30 min at room temperature.

After washing in CB buffer, samples were dehydrated and embedded in Epon resin, then cut into 10 micrometer longitudinal sections on a Reichert microtome. Sections were placed on microscope slides, flattened in a 60°C oven, stained with toluidine blue and photographed under a regular Zeiss transmission light microscope at magnification 10X.

#### In situ hybridization

To assess the dorsoventral distribution of long-wavelength opsin mRNAs *LWRh1* and *LWRh2*, we dissected and fixed adult male and female Apodemia mormo eye tissues and performed fluorescent in situ mRNA hybridization on thin eye cryosections.

##### *Tissue preparation*

Adult *Apodemia mormo* were collected in August 2020 from the Umtanum campground or I92S Viewpoint (46.85552N 120.48502W, WA, USA) (Table S6). They were kept in the dark at 5 degrees day and night in individual 7x6x5cm plastic containers with moist toweling bottoms. Daily, they were removed, warmed, and fed with unfiltered honey water, then returned to the dark.

The eyes of three male and three female individuals were dissected under a light microscope using RNAse-free dissection scissors. After removing palpi and proboscis, antennas were cut to leave 2-3mm for relative dorsoventral and left-right orientation, and both eyes were separated vertically using a sharp razor blade. Using fine forceps, individual eye tissues cleaned from extra surrounding scales, were gently placed in sterile 1.5mL tubes filled with fresh 4% paraformaldehyde (PFA) and cacodylate buffer 0.1M in phosphate buffer saline (PBS) for two hours at room temperature (RT). Tissues were rinsed once with 0.01M PBS at pH 7.2 and immersed in 25% RNAse-free sucrose for 15 min at RT then overnight at 4 °C. Individual eyes were rinsed in PBS 3 times then placed in a dorsoventral orientation in PVC base molds (15x15x5mm) (Fisher Scientific) containing CellPath OCT embedding matrix (Fisher Scientific) and frozen on a cold metallic holder placed in contact with liquid nitrogen. Molds were wrapped individually in aluminum prior to storage at –80 °C. Frozen eyes were sectioned with a cryostat (Microm HM 560) and 10 µm thick cryosections were mounted on VWR Superfrost Plus Adhesion slides and stored at –80°C until use.

##### *Synthesis of cRNA Probes*

A pair of gene-specific primers were designed to match either the *LWRh1* or *LWRh2* opsin coding mRNA, and the T7 promoter sequence was added in the reverse primer (**Table S7**). Opsin-specific DNA amplicons spanning 900-912 bp were amplified in a 100µL polymerase chain reaction containing 100 ng *A. mormo* eye cDNA, 50 µL Phusion High-Fidelity PCR master mix (NEB), and 2 µL forward and reverse primer mix (50 µM). A five-microliter aliquot was analyzed by DNA electrophoresis to confirm amplification, and 5 µL of the PCR reaction were purified using EXO-SAP followed by direct Sanger Sequencing to confirm opsin-specific amplification. A volume of 90 µL was purified using the NEB PCR purification kit, eluted in 10 µL pure water followed by quantification using Qubit. For each 20 µL in vitro transcription reaction, 1 µg of purified DNA template was combined with 2 µL reaction buffer (10x), 2 µL of digoxigenin- (DIG, Roche) or fluorescein- (FITC, Sigma-Aldrich) containing NTP labelling mixture, 1 µL DTT (100mM), 0.5 µL (20U) RNAsin (Promega), and 2 µL T7 RNA polymerase (NEB), and incubated for 2h at 37 °C in a thermocycler. Reactions were then supplemented with 2 µL (40U) DNAse I and incubated for 15 min at 37°C, prior to adding 2 µL EDTA (200 mM). To verify cRNA probe synthesis, 2 µL of each reaction were denatured at 95 °C for 3 min in a thermocycler then plunged in ice for 20 sec and loaded on a 1% agarose gel for DNA electrophoresis. cRNA probes were purified by ethanol precipitation as follows: probes were diluted in 380 µL RNAse-free water, 1 µL glycogen, 40 µL 7.5M $NH_4OAc$ and 1 mL 100% EtOH and incubated overnight at −20°C, then spined at 13000 rpm at 4°C for 30 min, prior to removing the supernatant. Dried pellets were redissolved in 50 µL pure water, quantified using Qubit, and stored at -80 °C until hybridization.

##### *Fluorescence in situ hybridization*

On Day 1, slides were thawed for 5 min at RT in 1× PBS then fixed for 10 min at RT in 4% PFA in PBS in an Rnase-free Coplin jar. Following fixation, slides were washed 2× 10 min in 1× PBS, acetylated in freshly made acetylation solution (0.1M Triethanolamine, 0.25% Acetic anhydride (Sigma-Aldrich)) with gentle agitation for 10 min at RT, followed by 3 washes of 2 min with 1× PBS. Slides were gently blot-dried on a Kim wipe, placed horizontally in a hybridization chamber humidified with 20mL 5× Saline Sodium Citrate (SSC). Prehybridization buffer (500 µL, 50% Formamide, 25% SSC 20×, 10 mg Herring sperm DNA, 10% 50× Denhardts, 250 µg Yeast RNA) was added on each slide. Slides were covered with parafilm and allowed to incubate for 2h at RT in the closed chamber. Slides were blot-dried and 100 µL of hybridization solution (prehybridization solution containing 1 mL of 50% Dextran Sulfate) and opsin-specific *LW1* (DIG) and *LW2* (FITC) heat-denatured cRNA probes at 1 ng/µL and overlaid with HybriSlip Hybridization cover (Fisher Scientific). Probe hybridization took place for 16 hours at 68°C in the tightly sealed hybridization chamber humidified with 20mL SSC 5× in 50% formamide.

On Day 2, for post-hybridization, slides were blot dried and transferred in a Coplin jar filled with 5× SSC for 5 min incubation at 68 °C, then washed with three successive exchanges with 0.2× SSC for 20 min at 68 °C, then with 0.2 SSC at RT for 5 min. Blot-dried slides were placed horizontally in an incubation chamber and equilibrated with 250 µL TNT buffer for 5-10 min (100 mM Tris pH7.5, 150 mM NaCl, 0.05% Tween) prior to adding 500 µL anti-fluorescein POD (Roche), 1:250 in blocking buffer (TNB:100 mM Tris pH 7.5, 150 mM NaCl, 0.5% blocking powder TSA, Perkin Elmer) for 3h at RT. After three rinses in the TNT buffer, slides underwent 6 washes of 10 min in a Coplin jar filled with TNT buffer. Slides were placed back in the incubation chamber, 100 µL of a TSA-Cy5 (Akoya Biosciences) was applied followed by a 10 min incubation at RT, followed by 3 washes with TNT at RT. Slides were incubated for 1hr at RT with 3% $H_2O_2$ in PBS, washed with PBS three times for 5 min and equilibrated with TNT for 5 min at RT. One milliliter of a 1:250

anti-DIG-POD antibody solution (Roche) in TNB was added prior to covering slides with parafilm and kept at 4°C overnight in the dark. The next day, slides were washed with TNT buffer and incubated for 10 min at RT with 100 µL of a TSA-Cy3 solution (Akoya Biosciences). Slides were washed three times with TNT for 5 min then placed in TNT for a few hours, blot dried, prior to adding 40 µL of mounting medium.

#### *Fluorescence microscopy*

Imaging was performed on an Axio Imager M2 epi-fluorescent microscope (Zeiss) with Z-drive motorization and single-band filter cubes (FITC: EX470nm/EM525nm, Cy5: EX631nm/EM700nm (Zeiss). Images were acquired using a 10× C-Apochromat objective (NA 0.45, **Fig. 2C**) or using a 40× EC Plan-Neofluar objective (NA 1.30, oil immersion, **Fig. 2E** and **Fig. S3**).

### Electrophysiology and visual pigment template fitting

#### Electrophysiology

Spectral and polarization sensitivities of photoreceptors were measured in three *A. virgulti* as described previously for other butterflies (24). Briefly, the insects were immobilized with beeswax and resin, positioned on a goniometric stage and centered into the recording set-up. Sharp borosilicate microelectrodes (R≈150 MΩ), filled with 3M KCl, were inserted through a small hole in the cornea of the living butterfly and advanced in the dorso-ventral direction with a micromanipulator in 1.5 µm steps (**Fig. S5A**). Impaled cells were stimulated with a calibrated series of iso-quantal light pulses between 300 and 700 nm in 5 nm steps to determine spectral sensitivity, and at peak sensitivity wavelength with flashes, delivered through a rotating polarizing filter, to determine polarization sensitivity. Responses to graded intensity were recorded at the receptor’s sensitivity peak wavelength using 300-ms flashes across four log units of stimulus intensity in 0.2 log-unit steps. Voltage responses were transformed to yield sensitivity spectra. Tabulated spectral sensitivities, determined with single-cell recording are available in **Dataset S3.** In total, twenty-seven stable intracellular recordings were obtained across photoreceptor types; not all experiments were done on all cells due to experimental time window limitations. The numbers of analysed recordings per cell type are specified in each figure panel.

#### Visual pigment template fitting

The photochemistry theory of bistable visual pigments and the phototransduction processes triggered by rhodopsin-metarhodopsin conversion was laid out in Cronin and Goldsmith (1982) (25), Stavenga and Schwemer (1984) (26) and Stavenga (2010) (27). The sensitivity spectrum for both the electrical and pupil response of a single photoreceptor generally has the same shape as its rhodopsin absorption spectrum, however the intracellular sensitivity spectra may be broadened by self-screening and modified by synaptic interactions. Rhodopsin as well as metarhodopsin absorption spectra can be approximated by templates parameterized by their alpha peak wavelengths and the relative amplitude of the UV beta peaks (28, 29).

The absorbance difference spectra were fitted with linear combinations of two templates, yielding the ratio of metarhodopsin to rhodopsin alpha peak absorption amplitude $q_{\alpha}$. The pupil sensitivity spectrum from the selectively sensitized dorsal ommatidia was fitted with a single template, while the compound pupillary sensitivity spectra were fitted with a linear combination of four templates, with alpha peak wavelengths constrained to 360, 458, 508 and 600 nm.

The intracellular sensitivity spectra were grouped according to peak sensitivity wavelength. The grouped spectra were then fitted with a single template (**Dataset S3**). The intracellular sensitivity spectra of photoreceptors in the transition zone were fitted with a combination of two alpha peak template and a common UV beta peak template.

### Spectroscopy and optophysiology

#### Background: rhodopsin spectroscopy *in vivo*

Butterfly eyeshine is due to the reflecting tapetum (30-32) and enables *in vivo* measurements of visual pigment photochemical properties and the pupil response caused by visual transduction, using an epi-illumination microscope equipped with a half mirror, or with a specialized telemicroscope that enables viewing with higher aperture objectives (33, 34). The basic theory of eyeshine reflectance is laid out by Vanhoutte and Stavenga (2005) (35). A patch of colorful ommatidia can be observed by focusing on the eye surface. By lowering the focus to the center of the eye curvature, the luminous pseudopupil appears as a bright blob that is a superposition image of the reflections from the few ten to a few hundred ommatidia admitted by the objective aperture which can be conveniently measured with a spectrometer or a camera.

The eyeshine color changes notably during the exposure due to a change in absorbance associated with photoconversion between rhodopsin and metarhodopsin. The spectrum of reflected light is further determined by reflection at the multilayered tapetum and, in many species of butterfly, by the absorption by the stable red-transmitting, blue-green absorbing screening pigments that line the rhabdoms in a fraction of the ommatidia (36, 37).

Most of the spectroscopic signal comes from the photoreceptors R3-8, where photoconversion of LW rhodopsin (peak absorption wavelength range 510 - 600 nm) to its metarhodopsin form (peak absorption wavelength range 480-510 nm) takes place. At room temperature, LW metarhodopsin is broken down in 15-30 minutes, while LW rhodopsin is regenerated at a slower rate, typically >60 minutes (35, 38, 39). The process of metarhodopsin turnover is light-dependent (reviewed in(40)) and involves several proteins (41, 42).

The dark-adapted eyeshine reflectance spectrum of *Apodemia* butterflies is broadband, ranging from UV through far red, indicating a broad tapetum reflectance and an absence of screening pigments, similarly as in the nymphalids *Vanessa* (34, 43), *Nymphalis antiopa*, *Sipoeta stelenes*, *Inachis io* and *Junonia coenia* (44), *Polygonia* (35) and *Fabriciana* (29), enabling measurements of LW rhodopsin and metarhodopsin absorbance spectra across the whole UV-VIS spectral range.

#### Background: measurements of ERG and pupil spectral sensitivity

When photoreceptors are exposed to light, they depolarize and contribute to the extracellular electrophysiological response (electroretinogram, ERG). In each photoreceptor, depolarization also induces migration of distally located pupillary intracellular pigment granules towards the rhabdomere, where they absorb and scatter incident light, thus decreasing the eyeshine reflection. The pupillary response is an optical analogue of compound extracellular electrophysiological response (electroretinogram, ERG), as both combine the responses of several photoreceptor types with different spectral sensitivities and gain setpoints.

ERG and pupil sensitivity spectra are expressed as the reciprocal of the photon flux of the monochromatic light needed to elicit the criterion response. The compound sensitivity spectra can be modelled as the sum of spectral sensitivities of the underlying photoreceptor types, which can in turn be approximated with the rhodopsin template spectra (28). The obtained fractions are influenced both by the population size (number of photoreceptor cells) and by the gain settings. Under experimental conditions that selectively sensitize one photoreceptor spectral type (e.g. additionally illuminating the eye with constant dim monochromatic or bandpass light), pupillary responses to brief flashes can be obtained that reflect the sensitivity of a single photoreceptor spectral type (45). An analogous approach to selective sensitisation is selective adaptation with monochromatic light. This approach has been used in ERG recordings (46, 47), where it must be used with utmost care as it can be inconclusive or prone to overinterpretation due to the many contributing photoreceptor types. On the other hand, selective adaptation works well in intracellular recordings, where it can be used to separate the cell’s own from synaptic signals (48).

#### Methods

The photochemical absorption spectra of the red-peaking rhodopsin and its metarhodopsin were measured in living butterflies with two systems, a broadband spectroscopy system and a low-light spectroscopy.

##### *The broadband spectroscopy setup*

The broadband spectroscopy system employed a white LED and a diode-array spectrometer. The setup was built around a Leitz Orthoplan microscope equipped with a half-mirror epi-illumination attachment, a 10× objective (Olympus MPlan 10×, NA=0.25, Olympus UPlFlN 10×, NA=0.30), a white LED source (Soraa Series 1 with violet emitters (410 nm, GaN), converted from 230 V to constant current), a shutter (Thorlabs SHBH1, SC20) and a dispersive diode-array spectrometer (Ocean Optics USB2000) controlled from a Raspberry PI computer (29).

A living *Apodemia virgulti* female was used for this experiment. Measurements were performed from patches of 100~300 ommatidia. The dark periods (10 to 100 min) allowed the photoreceptors to remove metarhodopsin and synthesize rhodopsin (35, 38, 39). The dark periods were followed by a one-second-long exposure to bright broadband white light. The fifty spectra acquired with integration time 11 ms in each exposure were background corrected, $\log_{10}$-transformed and put into a spectro-temporal array that was globally fitted with an exponential decay function in the temporal dimension, yielding a single time constant, a baseline spectrum and a transient spectrum (29). The baseline spectra were not further analysed. The transient spectra corresponded to absorbance difference achieved during each exposure (**Fig. 4A**).

##### *The low-light spectroscopy setup*

The low-light scanning system was built around a bright-field incident-light microscope with an 8×, NA=0.18 objective. The setup employed a monochromatic source and a photomultiplier operated in photon counting mode (16, 38, 39, 43, 49, 50). The monochromatic light source consisted of a Xenon arc lamp, a monochromator, counter-rotating neutral-density wheels and a shutter. The second light source was a halogen-tungsten quartz lamp (45 W) attenuated with neutral density filters and a selectable long-pass filter.

The spectral sensitivity of the measurement system was calibrated against a reflectance standard (SRM-2003D, calibration traceable to USA National Bureau of Standards).

Short flashes (35-50 msec) of monochromatic light were attenuated to cause negligible photochemical change during the 30-sec spectral scans. The reference spectrum with maximum rhodopsin and zero metarhodopsin content was recorded after leaving the animal in darkness for several hours. Then, several spectra were measured, interleaved with trains of red-light pulses that created progressively larger metarhodopsin fractions. The final spectrum was scanned after 30 min in the dark, allowing for virtually all metarhodopsin to be removed. The final spectrum had virtually zero metarhodopsin content and, compared to the reference, a reduced content of rhodopsin. The absorbance difference spectra were calculated as the difference between the decadic logarithms of the reference spectrum and the measurement spectra.

The low-light scanning measurements were performed on *A. virgulti* of both sexes and one *A. deserti* male (formerly *A. mejicanus deserti*) (**Table S6**). A living butterfly was mounted in a slotted plastic tube placed on a goniometric stage and oriented with a particular eye region facing the microscope objective. Measurements were performed from patches of about ten to fifty ommatidia, focused on the center of the eye curvature until the individual eyeshines converged to a bright blob. After several hours of darkness, the photoreceptors were loaded exclusively with rhodopsin, and the reference reflection spectrum was scanned, followed by an alternation of flashing with bright bandpass-filtered red light (sequence 730 nm, 720 nm, 700 nm, 690 nm) and low-light scanning. The absorbance difference spectra were calculated as the difference between the $\log_{10}$-transformed measurement and reference reflection spectra. Flashing with the first long-pass filter >730 nm did not produce a measurable conversion to metarhodopsin. Flashing with the following filters caused progressively larger conversions to metarhodopsin. The final reflection spectrum was scanned after a 30–60-minute dark interval that allowed virtually all produced metarhodopsin to decay (35, 38, 39).

#### *Measurement of pupil and ERG sensitivity*

The low light scanning system was also used to measure pupil and ERG sensitivity spectra from the dorsal and ventral eye regions. The pupil response of a single ommatidium, seen as a decrease of reflection, is a compound response, caused by migration of distal intracellular pigment granules towards the rhabdom, due to the activation of the photoreceptor types present in the ommatidium (34, 45, 48). Here, the compound pupil response from about thirty ommatidia was monitored using a constant broadband light beam attenuated below the pupil threshold. At each scanned wavelength, the intensity of the monochromatic test flashes was increased until the threshold pupil response was elicited. The reciprocal of the threshold intensities yielded pupil action spectra. The action spectrum of dorsal green LWRh1 photoreceptors was isolated by employing selective pupil sensitization achieved by passing the monitor beam through a yellow (>550 nm) filter.

### Supplementary results (associated with Fig. 3, Fig. S4)

#### *Photochemical absorbance difference and saturation spectra*

Absorbance difference spectra obtained from the ventral eye region were consistent for low-light scanning and broadband spectroscopy measurements (**Fig. 3A**). The difference spectra were fitted with two templates of Govardovskii, yielding consistent estimates for rhodopsin with absorption peak wavelength nearing 600 nm (598~604 nm), and for its metarhodopsin, absorbing maximally near 510 nm (**Fig. 3B**, **Table S3**). The shape of the final absorbance difference spectrum obtained with the low-light spectroscopy was essentially identical to the rhodopsin template (**Fig. 3B**).

The maximum absorption of metarhodopsin is higher than rhodopsin’s, the ratio is $q_{\alpha} \sim 1.35$ (**Fig. 3A**, *inset*). The main isosbestic wavelength is around 555 nm, the second isosbestic wavelength at 417 nm indicates that in the UV range, rhodopsin absorption is higher than metarhodopsin absorption (**Fig. 3A**, *blue ticks*). While the relative amplitudes of beta peaks ($r_{\beta R}$, $r_{\beta M}$) could not be accurately estimated with the full model, the simplified model with a shared beta peak (29) yielded rhodopsin beta peak absorbance excess, $r_{\beta\Delta} = r_{\beta R} - q_{\alpha} \cdot r_{\beta M}$. Taking $r_{\beta R}=0.40$ hinted by electrophysiological data (**Fig. 3D**), the absorbance excess $r_{\beta\Delta} \sim 0.20$ estimated from the simplified model, and alpha peak absorption ratio $q_{\alpha}= 4/3$, the relative amplitude of metarhodopsin beta peak was estimated to $r_{\beta M} = 3/4*(0.40-0.20) = 0.15$. The parameter estimates are listed in **Table S3**.

The saturation spectrum $f_M(\lambda)$, showing the equilibrium metarhodopsin fraction achieved by long illumination with monochromatic light was predicted from the templates for rhodopsin $g_R(\lambda)$ and metarhodopsin $g_M(\lambda)$ using equation $f_M(\lambda) = 1/(1 + \Phi \, q_{\alpha} \, g_M(\lambda) / g_R(\lambda))$, with quantum efficiency ratio assumed to be $\Phi = \gamma_{M>R}/\gamma_{R>M} = 2/3$ (26). The saturation spectrum (**Fig. 3B,** *dotted trace*) predicts that prolonged illumination with monochromatic red (620 nm) produces virtually only metarhodopsin, $f_M \sim 0.99$, while the lowest metarhodopsin fraction $f_M \sim 0.15$ would follow a prolonged illumination with monochromatic blue (480 nm) light.

#### *Pupil sensitivity spectra*

In the first experiment, the eyeshine reflection was monitored using a constant sub-threshold monitoring light beam. During the wavelength scan, the photon flux of the monochromatic flashes was adjusted until a threshold pupillary response was elicited. **Figure 3C** shows the pupillary action spectra from dorsal and ventral eye regions (*gray and dark-red trace,* respectively), fitted with a sum of four visual pigment templates constrained to 360, 455, 505 and 605 nm. The estimated UV and blue component fractions of the compound pupil sensitivity spectra (**Fig. 3C**, *inset*) were together higher than ¼ expected for equal photoreceptor contributions of photoreceptors, likely due to the higher gain of UV and blue receptor types.

The second experiment was performed on the dorsal eye region only. The monitoring beam was passed through a yellow filter (>550 nm) and its intensity increased to elicit a small pupillary response, assumed to be only due to green-sensitive photoreceptors R3-8. The intensity of the scanning monochromatic beam was adjusted until a somewhat larger response was elicited. Under these conditions, the additional pupil response elicited by brief monochromatic flashes was only due to the pupil action of the green photoreceptors, because the UV and blue photoreceptors R1-2 remained fully dark-adapted and their pupils were too slow to respond. This pupil action spectrum (**Fig. 3C**, *sky diamonds*) could be fitted with a single template peaking at 505 nm (**Fig. 3B**, sky trace). The compound pupil response spectra are also shown in **Figure S4.**

##### *ERG sensitivity of the dorsal eye*

The ERG sensitivity spectrum was measured in the dorsal part of the eye at two electrode depths and was also fitted with a linear combination of four templates (**Fig. S4**). Again, the estimated UV and blue component fractions were together higher than ¼. Additionally, the contribution of UV and blue components in the proximal ERG electrode measurement decreased in favour of the R505 component, suggesting that photoreceptors R1-2 may have rhabdoms predominantly in the distal tier, similarly as it has been shown for ERG recordings from *Pieris rapae* (46).

#### Rhodopsin sensitivity and thermal noise (Fig. S8)

The model for vertebrate visual pigments (51) shows a high dependence of the thermal (dark) conversion rate on the rhodopsin peak absorbance wavelength (**Fig. S8a**). The conversion rate for a rhodopsin molecule with the absorption peak at 600 nm is about 250× higher than that of rhodopsin with the peak at 500 nm. A photoreceptor with $10^8$ rhodopsin molecules with the absorption peak at 600 nm detects between 1 $s^{-1}$ and 25 $s^{-1}$ thermal R→M transitions resulting in transduction bumps (membrane depolarisation events) in the dark, where the lower and higher bound are given for rods and cones, respectively.

The red limbs of rhodopsin templates are approximately straight when shown on logarithmic ordinate (**Fig. S8b,** *solid traces*). A rhodopsin with absorbance peak at 600 nm has ~10% of peak sensitivity at 700 nm. The sensitivity at 700 nm is additionally being reduced ~10× for each 25 nm blue-shift of the rhodopsin peak wavelength (*black diamonds*). Photoreceptors with red-sensitive rhodopsins have a higher dark bump rate and thus elevated intrinsic (thermal) membrane noise, resulting in a smaller dynamic range and a reduction of detectable contrasts (**Fig. S8b**, *dashed traces*). The model shows photoreceptors expressing rhodopsin peaking at 600 and 500 nm having thermal bump rates 10 $s^{-1}$ and 1 $min^{-1}$, respectively. The latter rate ($10^{-1.8}$ $s^{-1}$) is higher than the rate measured for locust green photoreceptors with $A_1$ retinal (dark rate 10 $hr^{-1}$ = $10^{-2.5}$ $s^{-1}$ (52); peak wavelength 510~515 nm, (53)).

Finally, a conceptual model (**Fig. S8c**) illustrates the hypothesis that as the rhodopsin absorbance is red-shifted, its sensitivity diminishes. Assuming that LW metarhodopsins with absorption peaks around 500 nm all have very similar peak extinction coefficients, one might expect that the peak absorption ratio of metarhodopsin to rhodopsin would be smaller for red-shifted LW rhodopsins. The experimental data on absorption ratios of butterfly LW rhodopsins is too scarce to provide an insight (29). The reduction of effective sensitivity could be due to either lower alpha peak extinction coefficient, or lower quantum efficiency of R→M transition. This hypothesis has to our knowledge not been theoretically nor experimentally tested.

### Reflectance measurements

#### Methods

##### *Wing reflectance measurements*

Dried *Apodemia mormo* forewings (FW) and hindwings (HW) from three male individuals (U1, U2, U3) and one female individual (MAN4F) (**Table S6**) were removed with a scalpel and carefully handled from the thorax-junction edge with flat forceps to preserve scales. Wings were placed on a black foundation support. Four wing surfaces of *A. mormo* were measured: dorsal forewing, ventral forewing, dorsal hindwing and ventral hindwing. Each wing surface was measured at three spots: one in the proximal region, close to the thorax, and two in the distal region, near the wider wing edge, with three technical replicate measurements per spot, resulting in nine measurements per surface per individual, providing 36 measurements per wing-surface category. Reflectance spectra were collected in the range 200 to 700 nm with USB2000-UV-VIS-ES Spectrometer, using HPX-2000 light source and a bifurcated light probe (fiber diameter 200 µm, NA 0.22) and SpectraSuite software (all Ocean Insight). The spectrometer was calibrated against black and white reflectance standards.

##### *Plant reflectance measurements*

Flowers, leaves, and stems were sampled from live *Eriogonum fasciculatum* (California buckwheat) plants from Irvine, CA across a continuous range of developmental stages, from fresh to senescent, capturing intermediate stages of color change. Flowers had a range of petal colors, varying from pinkish-whitish to rusty red as observed from a human eye perspective. Individual petals were not measured. Biological replicates of flowers, leaves, and stems were sampled across this color gradient. Reflectance spectra were collected with an R400-7-UV-vis bifurcating cable, a DH2000 deuterium-halogen light source, and USB2000 spectrometer (Ocean Insight, Dunedin, FL), with data visualized and captured in OceanView software (version 2.0.20). Flower categories were arbitrarily assigned colors based on human perception: white, red, red-pink, pink-red, pink, red tips/pink base. Vegetative categories were green, yellow, yellow-green leaves; green, yellow and red stems. In each category, one to ten samples were measured with five replicates per sample. The final dataset contained 16 categories (four wing surfaces, six floral categories, and six vegetative categories). Category names are listed in **Table S7**.

##### *Resampling and simulation of human-visible colors*

Reflectance spectra were resampled to 1 nm using local regression (LOESS) over the range 300-760 nm. The colors used for displaying reflectance spectra and markers were modeled using the CIE 1931 2° standard human observer under D65 illuminant, converted into sRGB color space, brightened (×1.15) and saturated (×1.20). Reflectance spectra are provided in **Dataset S4**. The irradiance spectra used in the visual contrast model were obtained by multiplying the reflectance spectra with the CIE D65 daylight illuminant.

#### *Wing coloration*

Fore- and hindwings were first oriented with their dorsal side facing up. Wings were mounted on double sided sticky paper and imaged on a confocal microscope at different magnifications. Scale colour distribution was estimated from measuring the cumulative coloured areas relative to the total wing area obtained using the Fiji polygon function scaled to the light microscopy photographs. Colour Threshold was used to optimize targeting of each type of coloured scale.

#### *Microspectrometry of single scales*

Images and reflectance spectra from single scales were collected with a Zeiss Axioskop 5 microscope with objectives HD Epiplan 20x0.60, HD Epiplan 50x0.95, LD Epiplan 50x0.55 and Ultrafluar 10x0.25 (all Zeiss ICS). The light source was an XBO lamp for transmittance measurements and a phosphorescent white LED with violet (410 nm) and blue (440 nm) emitters (Soraa CC2 series for reflectance measurements. Images were acquired with a RGB camera (DFK 38UX304, pixel pitch 3.45 µm, The Imaging Source, Bremen, Germany) and processed with ImageJ/Fiji (54). Reflectance spectra were collected via a side port and focused by the tube lens on a 200 µm fiber (FC-UVIR200, Avantes, Apeldoorn Netherlands) attached to a CCD spectrometer (AvaSpec-ULS2048XL-EVO, Avantes). Because a diffusive white standard (Avantes) was used as the reference, the reflectance of the scales can be higher than unity, depending on the specularity and the objective numerical aperture (55). For the objective 20x0.60 NA, the diffuse reflectance of 1 roughly corresponds to the specular reflectance of the first surface of the glass slide (nominally about 0.05). The measurement, reference and dark spectra were processed in GNU Octave (56) using a low-pass filter (function sgolay). The calculated reflectance and transmittance spectra were matched to their average in the least squares sense.

#### *Macrophotography*

The severed wings of *Apodemia mormo* were placed on a flat gray surface with dorsal sides facing a downward-looking Sony α6000 camera that had the UV/NIR block filter removed (https://www.infraredcameraconversions.co.uk/). The illumination was provided by hand-held LED torches that were moved around the specimen in order to illuminate it from different angles. The monochromatic LED torches were emitting UV (365 nm), red (620 nm) and NIR (850 nm) light. A torch with a phosphorescent white LED was used to produce standard RGB images. With each illuminant, about 50 images of the specimen illuminated from different illumination directions were taken. The stacks were loaded into ImageJ where median and maximum projections were calculated and put into a montage.

#### *Scanning electron microscopy*

Single-coloured wing regions were excised and sputter-coated with gold. Prepared samples were observed with a ZEISS Ultra Plus scanning electron microscope at several magnifications.

#### Supplementaty results (associated with Fig. S6, Fig. S10)

In *A. mormo*, orange-golden scales are concentrated on forewings and absent on hindwings. In *A. virgulti*, both dorsal fore- and hindwings have orange scales. Orange and brown wing patches are dark in the UV (**Fig. S6A**). The cover scales are larger than the ground scales (**Fig. S6C**). Brown scales likely contain melanin. Orange scales contain a pigment that has the absorption peak around 460 nm. The absorbance of unbeaded white cover and white medium scales was virtually zero over the visible spectrum. The small white scales contain beads, presumably containing a UV-absorbing pigment. The beads enhance scattering and UV absorption (**Fig. S6H**).

**Figure S10** shows a simulation of the butterfly habitus under diffuse sky conditions (*rows 1&3*, median stacks projections) and a simulation of the habitus under an ideal spatial arrangement of the point source (sun), the butterfly, and the observer (*rows 3&4*, maximal stack projections). Specularity is incread from short to long wavelengths and is especially prominent at 850 nm, where the pigments in the wing scales have little absorption. The brightening is both due to specular reflections from the scales and from the exposed wing membranes.

### Modeling of color discriminability

Numerical modelling of object discriminability based on color vision was conducted in the programming environment R using the package *pavo* (Maia et al., 2019). The object spectra were based on the reflectance spectra of *Apodemia mormo* wing surfaces and *Eriogonum fasciculatum* tissues, multiplied with the CIE D65 daylight illuminant. The photoreceptor spectral sensitivities were based on the electrophysiological data.

#### Estimation of receptor noise from electrophysiological recordings

Weber fractions used in the receptor-noise model were obtained from the recordings of photoreceptor voltage responses to stimuli graded over the intensity range ($\log_{10}(I/I_{max})$) -4 to 0 in steps 0.2 that were acquired as a part of the calibration for the spectral and polarization sensitivity measurements. The wavelengths of the graded monochromatic stimuli corresponded to the photoreceptor’s peak sensitivity {360, 440, 500, 600 nm}. Example traces for the four types of photoreceptors are shown in **Fig. S7A**.

Photoreceptor’s tonic (plateau) response voltages ($V$) were fitted with a Hill function, with free parameters the half-maximum intensity ($I_{50}$), the slope at $I_{50}$ ($n$) and the maximum response amplitude ($V_{max}$). The sigmoidal fits are shown in **Fig. S7B**. To enable pooling across the cells of the same type, their individual response range was normalized as ($\mu_V/V_{max}$). The variance of the voltage trace as a function of the normalized response range is shown in **Fig. S7C**. UV- and blue-sensitive photoreceptors have higher noise than green- and red-sensitive photoreceptors.

The noise to signal ratio (NSR) was estimated as the standard deviation of the plateau voltage signal divided by the average plateau amplitude, ($\sigma_V$ / $\mu_V$). Because quantum shot noise depends on response level (Laughlin, 1976), the NSR estimates were binned into quartiles of the normalized response curve. **Fig. S7D** shows NSR of the four photoreceptor types separately for the four quartiles of normalized voltage response. NSR is the highest in the first quartile of normalized response amplitude where the photoreceptor noise is dominated by shot (bump) noise (**Fig. S7A**, *green circles*). The NSR in the third quartile of the response range ($Q_3$, 0.50-0.75 $\mu_V/V_{\text{max}}$) was used as the photoreceptor’s Weber fraction, the smallest proportional change in stimulus intensity that the receptor can reliably discriminate. This part of the response range represents the steep region of the photoreceptor dynamic range, where changes in stimulus intensity produce large response differences, allowing best discrimination of small contrasts. The Weber fractions of green and red photoreceptors were further divided by $\sqrt{6}$ to account for signal averaging in the ommatidium. The Weber fractions (UV: 0.138; B: 0.123; G: 0.0445; R: 0.0396; **Table S5**) served as the receptor-type specific noise parameters for the color vision models.

#### Receptor noise model

Receptor sensitivity spectra were obtained from the templates fitted to electrophysiological spectral sensitivity curves from *A. virgulti* (**Fig. 3D**). Weber fractions were obtained from the noise in the photoreceptor responses to graded intensity stimuli (**Fig. S7**). The object spectra were calculated from the reflectance spectra (**Fig. 4A**) multiplied with the CIE D65 daylight illuminant. The dorsal and ventral color vision systems were modeled using photoreceptor fractions set to represent one UV, one B, and six long-wavelength receptors (dorsal G, ventral R) per ommatidium, neglecting photoreceptor R9 (57). Receptor noise has to our knowledge been rarely measured in butterfly photoreceptors (58) or used for modeling of color systems in butterflies (59-62).

Receptor quantum catches were calculated using the module *vismodel* of the package pavo (63) without relative normalization. Chromatic contrasts between all object pairs were calculated using the receptor noise-limited model (Vorobyev and Osorio, 1998; implemented in pavo module *coldist*) for the ventral system ($\Delta S_{\text{UBR}}$) and for the dorsal system ($\Delta S_{\text{UBG}}$). Achromatic (luminance) contrasts were calculated for the dorsal green receptor ($\Delta L_{\text{G}}$) and the ventral red receptor ($\Delta L_{\text{R}}$). The unit for the contrast is just-noticeable difference (JND), where a value $<1$ may be considered non-discriminable, and larger values indicate better discriminability. The contrast loci for the two chromatic and two achromatic systems were displayed using multidimensional scaling (MDS). The projections were aligned by a rigid transformation (rotation, reflection and translation), so the orientation of the MDS space and zero reference have no biological interpretation. The relative performance of the two dorsal and ventral visual systems was quantified using a binary logarithm of the chromatic contrast ratio, $\log_2$ ($\Delta S_{\text{UBG}}$ / $\Delta S_{\text{UBR}}$), or the achromatic (luminance) contrast ratio, $\log_2$ ($\Delta L_{\text{G}}$ / $\Delta L_{\text{R}}$).

##### *Chromatic and achromatic contrasts*

The 16 pooled illuminance spectra formed 120 contrast pairs. Chromatic contrasts between pairs are shown in JND units in the matrix in **Fig. S8A.** The upper triangular matrix lists the contrasts in the dorsal UBG system, the lower triangular matrix lists those in the ventral UBR system. Most object pairs exceeded the threshold chromatic contrast of 1 JND (a just noticeable difference with the given receptor noise) and were assumed to be discriminable. The contrasts below 1.2 JND are shown in magenta. The median chromatic contrast was slightly higher in the UBG system (5.8 vs. 4.8 JND). The strongest chromatic contrasts generally involved flower categories. The lowest chromatic contrasts in both visual system models were between similarly colored vegetative tissues and between wing surfaces.

Achromatic contrasts in the G and R receptor channels are shown in the upper and lower triangle of the matrix in **Fig. S8B**, respectively. Some object pairs showed large differences in achromatic contrast. For example, the pair (yellow leaf *vs.* ventral hindwing) was discriminable by the R photoreceptor type, while the pair (dorsal hindwing *vs.* red flower) was discriminable by the G photoreceptor type only. The highest achromatic contrast in both systems was predicted between red stems and flowers with red tip and pink base.

#### Concurrent comparison of dorsal and ventral systems

Concurrent comparison of the advantages of the dorsal (UBG,G) or ventral (UBR,R) was performed on the object pair data, each represented by a quadruplet of contrast values $\{\Delta S_{UBG}\ \Delta S_{UBR}\ \Delta L_{G}\ \Delta L_{R}\}$. The advantages were expressed as the difference of chromatic contrasts ($\Delta S_{UBG}-\Delta S_{UBR}$) and the difference of achromatic contrasts ($\Delta L_{G}-\Delta L_{R}$) rather than their $\log_2$ contrast ratio (used in Fig. 4). Positive values indicated an advantage for the two dorsal systems (UBG, G).

Achromatic and chromatic advantages are shown together for all object pairs as a scatterplot in **Fig. S8C**. The quadrants contain the following number of pairs: {SW=54, NW=15, NE 19, SE 32}. Discrimination by the ventral eye is advantageous in almost half of the comparison pairs (SW quadrant). The subsets of the data are shown in **Fig. S8D-F**. Advantages for the pairs involving wings are shown in **Fig. S8D.** Here, the NW & NE quadrants are empty, indicating that the UBR system is better than the UBG system for discriminating wings from other objects.

We then performed clustering to discover patterns in chromatic and achromatic advantages, irrespective of the assigned object categories. The objects were clustered according to their similarity, expressed as the contrasts produced by all four contrast systems against all other objects. Each object was thus described with 64-character weights (4 contrast systems, each with 16 contrasts; self-contrasts were set to 0).

The results of Ward clustering are shown in **Fig. S8G**. The order of objects obtained through clustering showed interesting patterns in chromatic and achromatic system advantages. They are shown as heatmaps for chromatic advantage (**Fig. S8H**) and achromatic advantage (**Fig. S8I**). In both heatmaps, red and cyan colors indicate the advantage for the ventral and dorsal system, respectively. While the wings did not cluster together closely, the color of their tiles is predominantly red tinted in the chromatic advantage heatmap (**Fig. S8H**), indicating that the UBR system is advantageous over the UBG system for their discrimination against other objects, as already shown in Fig. S7C. On the other hand, the dorsal achromatic system G seems to offer an advantage for discriminating red plant objects (red stem, red flowers, red/pink flowers) from most other objects (**Fig. S8I**, *cyan tiles*).

The quiver plot (**Fig. S8J**) shows the advantage vectors (taken from Fig 7C) and uses hue coding for the most advantageous contrast system. The full advantage for the ventral eye systems is indicated by bright, red-tinted tiles (SW vectors, 54/120 pairs, fractions obtained from Fig. S7C). Cyan-tinted tiles indicate object pairs where the dorsal eye has an advantage (NE vectors, 19/120 pairs) and mostly belong to comparisons between reddish and pinkish plant objects. Purple tiles indicate the object pairs – mostly red plant objects versus wings – where a combination of ventral chromatic (UBR) and dorsal achromatic (G) systems would be advantageous (SE vectors, 32/120 pairs).

### Supporting figures

#### Fig. S1. Merian element analysis and ML phylogeny

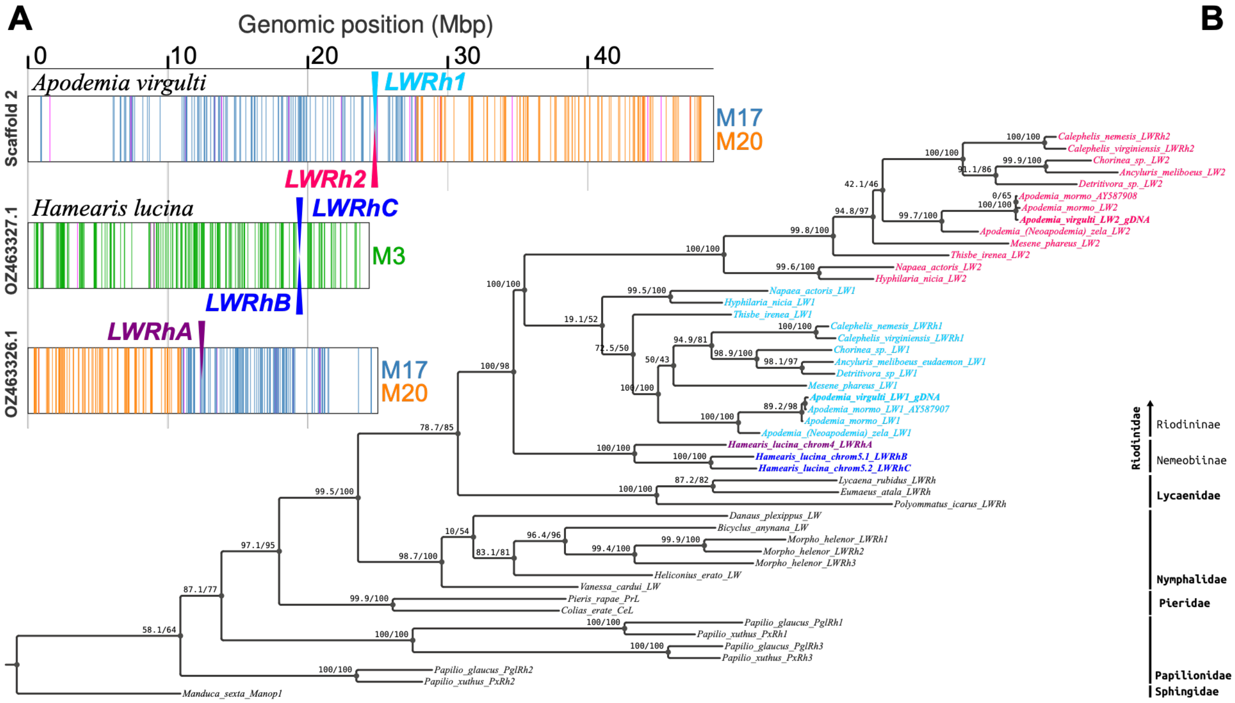


**Figure S1. Merian element analysis and Maximum likelihood opsin reconstruction.** (**A**) Merian analysis of *Hamearis lucina* and *Apodemia virgulti* scaffolds containing full-length *LW* opsin genes. *Bars* show chromosomes, vertical lines mark positions of individual BUSCO orthologs, colored by their assigned Merian element (M3 *green*, M17 *blue*, M20 *orange*, other M elements *magenta*). Triangles mark *LWRh* opsin gene positions, *purple*: single copy *H. lucina LWA* in OZ463326.1 (chrom. 4), *blue*: tandem duplicate *LWB* and *LWC* in *H. lucina* OZ463327.1 (chrom. 5); *cyan,magenta: LWRh1, LWRh2* genes *in A. virgulti* scaffold 2). **(B)** Constrained maximum-likelihood reconstruction (1,000 ultrafast bootstrap and SH_aLRT). Sequence accession numbers are in SI methods; new sequences are in **Dataset 1**.

### Fig. S2. Alignment of opsin transmembrane domains

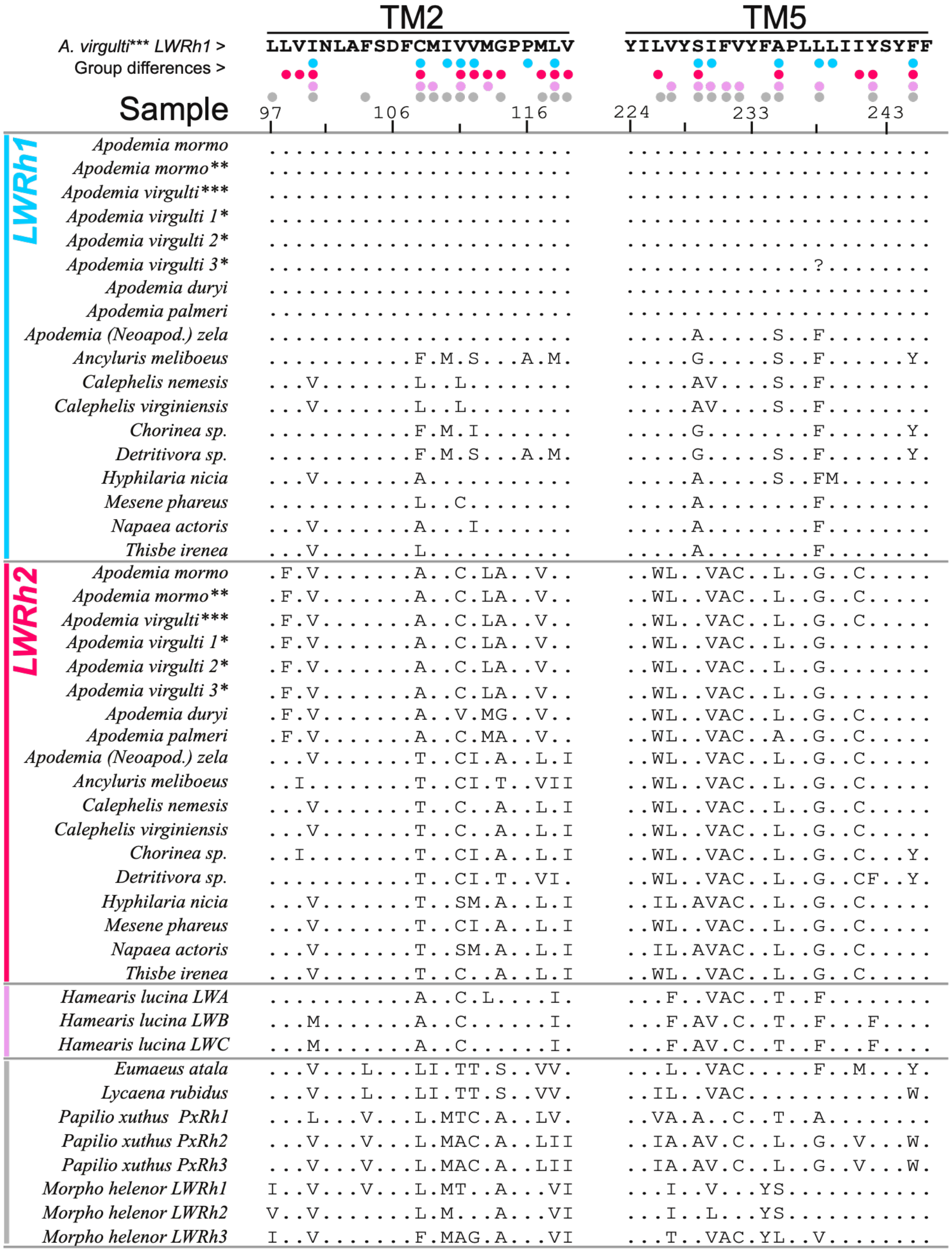

| | Sample | TM2 | TM5 |
|---|---|---|---|
| | *A. virgulti*** LWRh1* > | **LLVINLAFSDFCMIVVMGPPMLV** | **YILVYSIFVYFAPLLLIIYSYFF** |
| | Group differences > | | |
| | | 97 106 116 | 224 233 243 |
| ***LWRh1*** | *Apodemia mormo* | ....................... | ....................... |
| | *Apodemia mormo*** | ....................... | ....................... |
| | *Apodemia virgulti**** | ....................... | ....................... |
| | *Apodemia virgulti 1** | ....................... | ....................... |
| | *Apodemia virgulti 2** | ....................... | ....................... |
| | *Apodemia virgulti 3** | ....................... | ..............?........ |
| | *Apodemia duryi* | ....................... | ....................... |
| | *Apodemia palmeri* | ....................... | ....................... |
| | *Apodemia (Neoapod.) zela* | ....................... | .....A.....S..F........ |
| | *Ancyluris meliboeus* | ...........F.M.S...A.M. | .....G.....S..F......Y. |
| | *Calephelis nemesis* | ...V.......L..L........ | .....AV....S..F........ |
| | *Calephelis virginiensis* | ...V.......L..L........ | .....AV....S..F........ |
| | *Chorinea sp.* | ...........F.M.I....... | .....G........F......Y. |
| | *Detritivora sp.* | ...........F.M.S...A.M. | .....G.....S..F......Y. |
| | *Hyphilaria nicia* | ...V.......A........... | .....A.....S..FM....... |
| | *Mesene phareus* | ...........L..C........ | .....A........F........ |
| | *Napaea actoris* | ...V.......A...I....... | .....A........F........ |
| | *Thisbe irenea* | ...V.......L........... | .....A........F........ |
| ***LWRh2*** | *Apodemia mormo* | .F.V.......A..C.LA..V.. | ..WL..VAC..L..G..C..... |
| | *Apodemia mormo*** | .F.V.......A..C.LA..V.. | ..WL..VAC..L..G..C..... |
| | *Apodemia virgulti**** | .F.V.......A..C.LA..V.. | ..WL..VAC..L..G..C..... |
| | *Apodemia virgulti 1** | .F.V.......A..C.LA..V.. | ..WL..VAC..L..G........ |
| | *Apodemia virgulti 2** | .F.V.......A..C.LA..V.. | ..WL..VAC..L..G........ |
| | *Apodemia virgulti 3** | .F.V.......A..C.LA..V.. | ..WL..VAC..L..G........ |
| | *Apodemia duryi* | .F.V.......A..V.MG..V.. | ..WL..VAC..L..G..C..... |
| | *Apodemia palmeri* | .F.V.......A..C.MA..V.. | ..WL..VAC..A..G..C..... |
| | *Apodemia (Neoapod.) zela* | ...V.......T..CI.A..L.I | ..WL..VAC..L..G..C..... |
| | *Ancyluris meliboeus* | ..I........T..CI.T..VII | ..WL..VAC..L..G..C..... |
| | *Calephelis nemesis* | ...V.......T..C..A..L.I | ..WL..VAC..L..G..C..... |
| | *Calephelis virginiensis* | ...V.......T..C..A..L.I | ..WL..VAC..L..G..C..... |
| | *Chorinea sp.* | ..I........T..CI.A..L.I | ..WL..VAC..L..G..C...Y. |
| | *Detritivora sp.* | ...........T..CI.T..VI. | ..WL..VAC..L..G..CF..Y. |
| | *Hyphilaria nicia* | ...V.......T..SM.A..L.I | ..IL.AVAC..L..G..C..... |
| | *Mesene phareus* | ...V.......T..CI.A..L.I | ..WL..VAC..L..G..C..... |
| | *Napaea actoris* | ...V.......T..SM.A..L.I | ..IL.AVAC..L..G..C..... |
| | *Thisbe irenea* | ...V.......T..C..A..L.I | ..WL..VAC..L..G..C..... |
| | *Hamearis lucina LWA* | ...........A..C.L....I. | ...F..VAC..T..F........ |
| | *Hamearis lucina LWB* | ...M.......A..C......I. | ...F.AV.C..T..F...F.... |
| | *Hamearis lucina LWC* | ...M.......A..C......I. | ...F.AV.C..T..F...F.... |
| | *Eumaeus atala* | ...V...L...LI.TT.S..VV. | ...L..VAC.....F..M...Y. |
| | *Lycaena rubidus* | ...V...L...LI.TT.S..VV. | ..IL..VAC............W. |
| | *Papilio xuthus PxRh1* | ...L...V...L.MTC.A..LV. | ..VA.A..C..T..A........ |
| | *Papilio xuthus PxRh2* | ...V...V...L.MAC.A..LII | ..IA.AV.C..L..G..V...W. |
| | *Papilio xuthus PxRh3* | ...V...V...L.MAC.A..LII | ..IA.AV.C..L..G..V...W. |
| | *Morpho helenor LWRh1* | I..V...V...L.MT..A...VI | ...I..V...YS........... |
| | *Morpho helenor LWRh2* | V..V.......L.M...A...VI | ...I..L...YS........... |
| | *Morpho helenor LWRh3* | I..V.......F.MAG.A...VI | ...T..VAC.YL..V........ |

**Figure S2**. **Alignment of transmembrane domains TM2 and TM5 of lepidopteran LWRh opsins.** *Apodemia mormo* LWRh1 is the reference sequence (bold), with riodinid LWRh opsins indicated by brackets (LWRh1, *cyan*; LWRh2, *magenta*). *Dots* indicate positions identical to the reference. Colored circles indicate variable positions within TM2 and TM5 for LWRh1 (*cyan*), LWRh2 (*magenta*), *Haemaris* (*pink*), sequences obtained from select Lycaenidae, Papilionidae, Nymphalidae (*gray*). * Sequences from specimens used for electrophysiology, ** *A. mormo* cDNA (this study), *** LWRh opsin sequences from *A. virgulti* reference genome.

### Fig. S3. *LWRh1/LWRh2* mRNA colocalization in the transition zone photoreceptors R3-R4

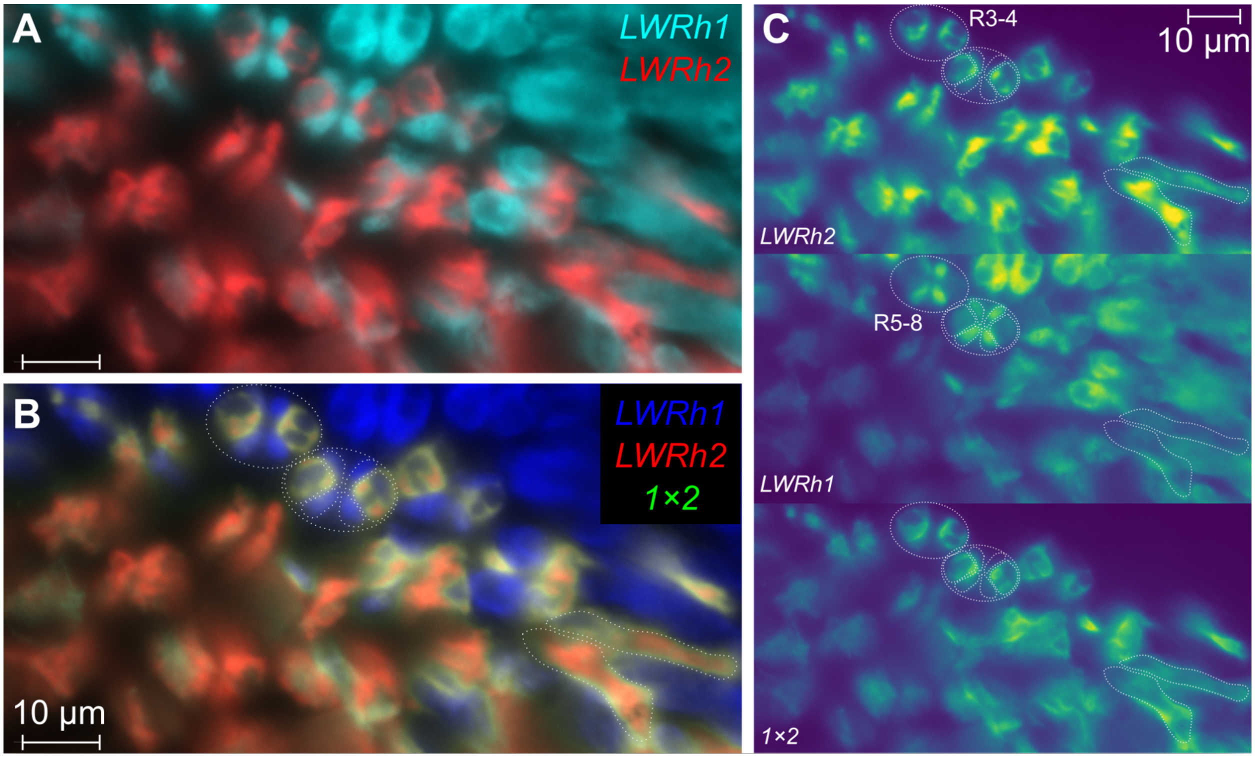


**Figure S3. LW1/LW2 mRNA colocalization in R3-R4 receptors in the transition zone of the female eye.** Zoom of Fig. 2E. (**A**) 2-channel merge: Cy3/*LWRh1* mRNA (*cyan channel*), Cy5/*LWRh2* mRNA (*red channel*). (**B**) 3-channel merge: Cy3 (*blue channel*), Cy5 (*red channel*), colocalization product (*green channel*); same channel mapping as in Fig. 2E. (**C**). The separate channels from B, using colormap “viridis”. (A,B,C) Scale 10 µm.

### Fig. S4. Spectral sensitivity measured using pupil and ERG response

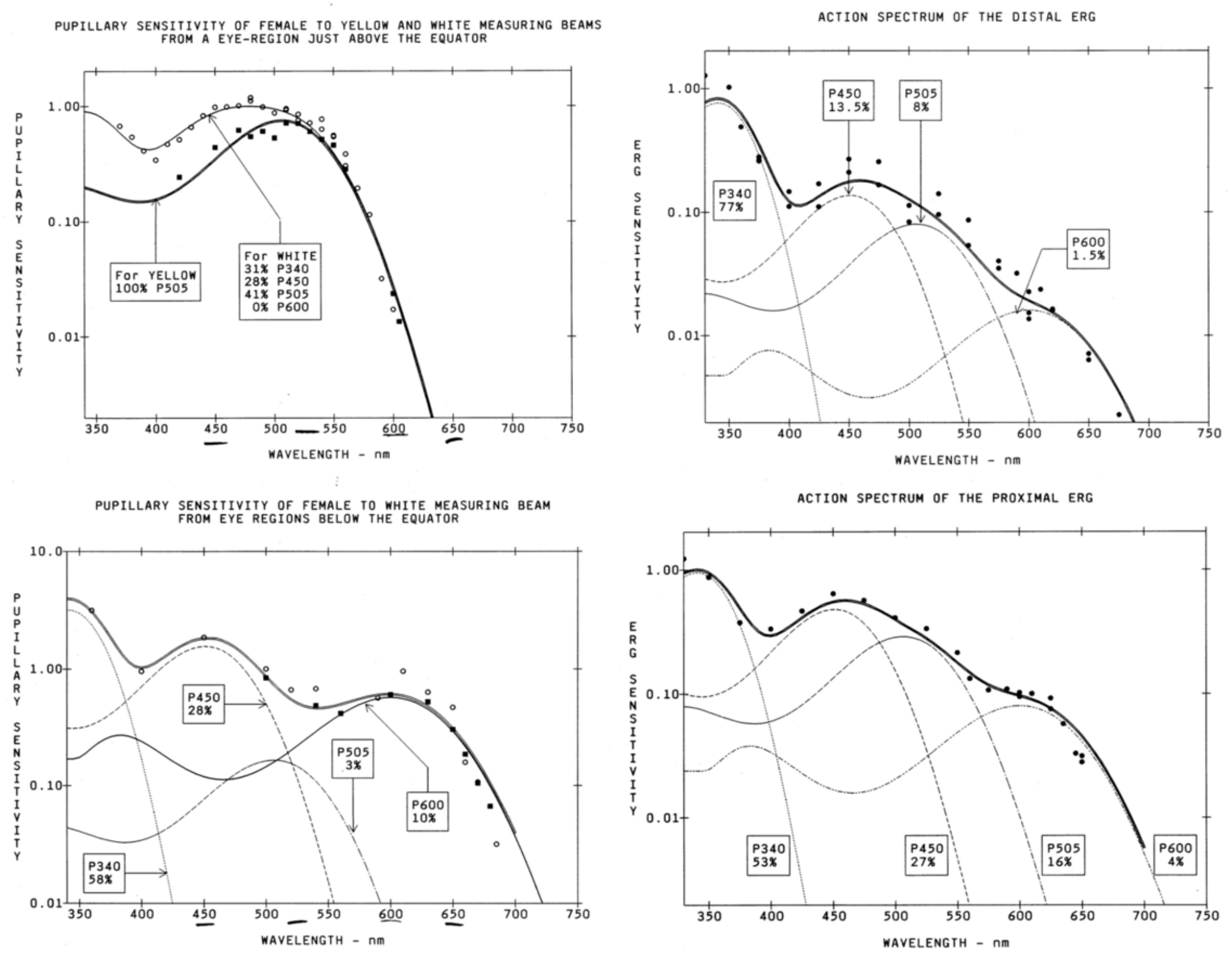


**Figure S4. Pupil sensitivity spectra and extracellular (ERG) compound sensitivity spectra.** ***Left column***: (*top left*) pupillary sensitivity measured from a female *Apodemia virgulti* above equator and (*bottom left*) below equator. The compound sensitivity was fitted as a sum of four visual pigment templates. The sensitivity of green photoreceptors was isolated using a yellow-filtered (>550 nm) test beam. This data is also shown in main Figure 2. ***Right column***: ERG sensitivity from the **ventral eye** of male *Apodemia virgulti* measured at two electrode depths, shallow/distal (*top right*) and deep/proximal (*bottom right*). ***Note*:** These graphs were a part of the presentation held at the annual ARVO meeting in Florida (1988) with the abstract published in Investigative Ophthalmology Supplement (64). The original 1988 fits used templates at 340, 450, 505 and 600 nm; the re-fits in Fig. 3C use 360, 455, 505 and 600 nm.

### Fig. S5. Spectral sensitivity of photoreceptors and laminar monopolar cells

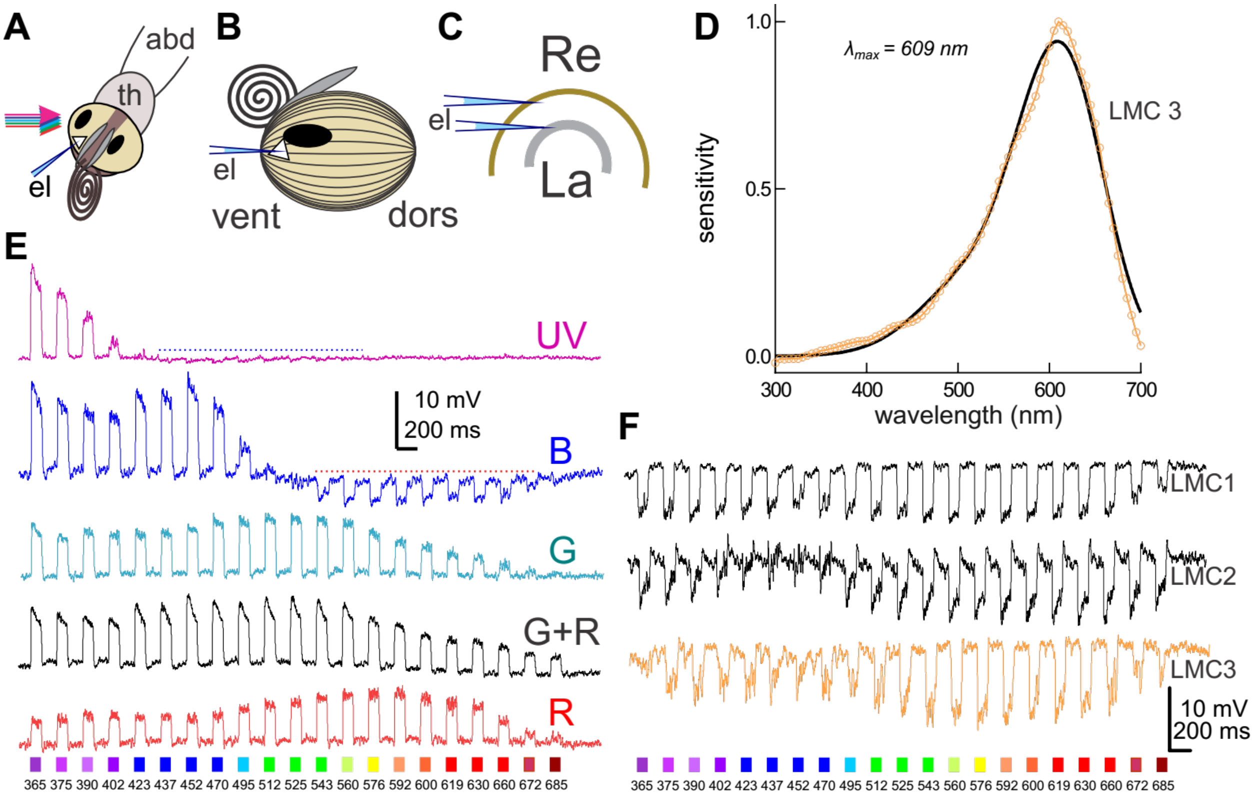


**Figure S5. Intracellular electric potential recordings of spectral sensitivity from photoreceptors and laminar monopolar cells. (A)** Specimen (*Th* thorax, *Ab* abdomen), tilted at 45°, with the microelectrode (*el*) inserted into the left eye through a small cut in the cornea (*white triangle*), stimulated from the side. **(B)** Side view of the head (*V* ventral, *D* dorsal side). **(C)** Longitudinal section of the head in (b), showing the microelectrode pathway in the retina (*Re*) or lamina (*La*). **(D)** Intracellular electric potential traces from the five spectral classes of photoreceptors, stimulated with the LED array (wavelengths in nm, indicated below). **(E)** Spectral sensitivity of a laminar monopolar cell (LMC) neuron measured with isoquantal monochromatic stimuli (*orange symbols*), fitted with the alpha peak template (*black trace*). **(F)** Intracellular electric potential traces from three LMC neurons, stimulated with the LED array; LMC 3 is analysed in detail in (E).

### Fig. S6. Characterization of single wing scales

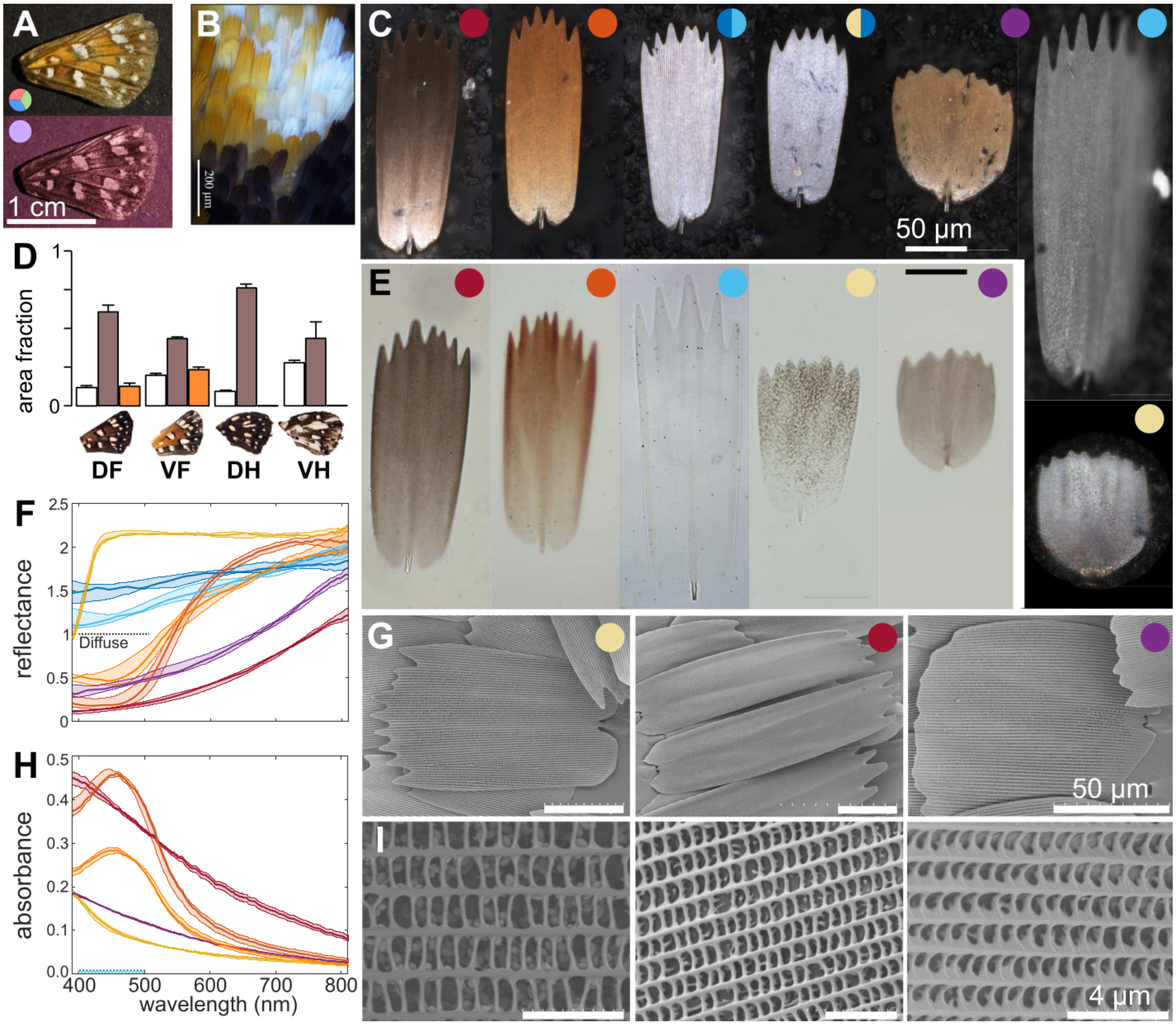


**Figure S6. Characterization of single scales from *Apodemia mormo* wings.** **(A)** Photograph of the ventral forewing in RGB and UV. **(B)** Photograph of colored scales on a dorsal *A. mormo* female forewing. Credit Michael Bok. **(C)** Epi-illumination brightfield images of brown, orange, or white mid-size unbeaded and beaded scale, brown small scale, white cover scale, white beaded scale. **(D)** Area fractions of scale colors on *A. mormo* wings, measured for four individuals (3 males and 1 female). *White* - white patches, *brown*: brown patches, *orange* - orange patches. *Insets* show wings from a male specimen that was used for reflectance measurements shown in Fig. 4. **(E)** Brightfield transillumination images of brown, orange and white cover, and beaded white scale in oil immersion, taken with LD Epiplan 50x0.55 NA objective. The white cover scale is hardly visible. **(F)** Reflectance spectra measured from single scales, using 50 µm illuminant spot with maximal aperture admitted by the EC Epiplan 20x0.60 NA objective, referenced against diffusive standard. The measurement spot 10 um was in the center of the illuminant spot. The traces show median and quartiles. **(G,I)** SEM images of single-colored scales in a dorsal forewing of a female *A. mormo*. Panels in (I) show the same scales as in (G) under higher magnification. **(H)** Absorbance spectra of immersed scales, taken with Ultrafluar 10x0.30 NA objective. The absorbance of white cover and medium scales was virtually zero and was thus not measured. The beaded scales seem to contain a UV-absorbing pigment peaking below 390 nm, the beads enhance scattering and UV absorption. *Color scheme* in (C, E, G, F, H): *orange* - orange cover scales, *brown* - brown cover scales, *mauve* - brown small scales, *sky* - white cover scales, *blue* - white medium scales, *beige/yellow* - beaded scales. *Scale bars* (A) 5 µm, (B) 200 µm, (C, E, G) 50 µm, (I) 4 µm. *Note*: In *A. mormo*, orange-golden scales are concentrated on forewings and absent on hindwings. In *A. virgulti*, dorsal fore- and hindwings have orange scales (not shown here) that are primarily concentrated on forewings similarly to *A. mormo*.

### Fig. S7. Receptor noise limited contrast model

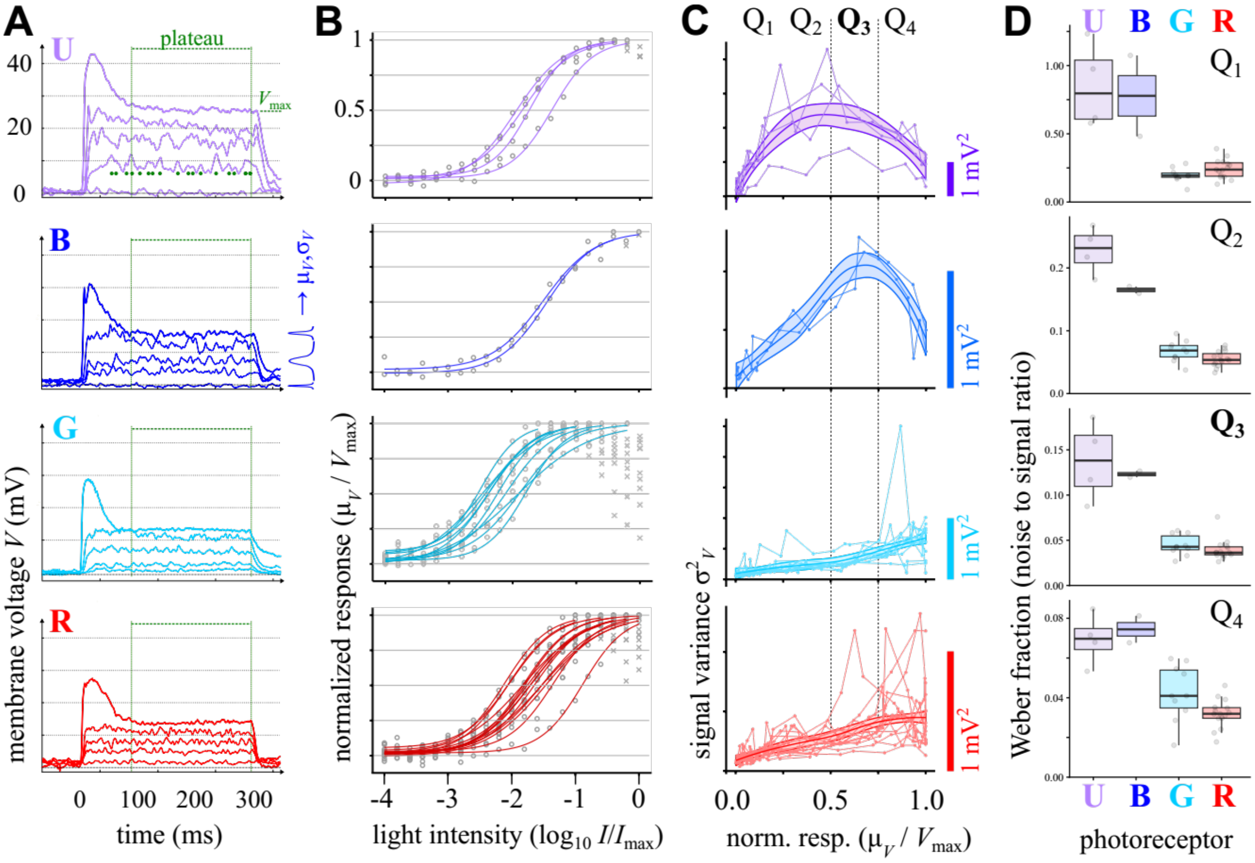


**Figure S7. Intensity–response functions of *Apodemia virgulti* photoreceptors and Weber fractions.** (**A**) Membrane voltage responses $V(t)$ from four cells belonging to ultraviolet (UV), blue (B), green (G) and red-sensitive photoreceptor classes to light pulses at intensities $\log_{10} (I/I_{max})=\{-4,-3,-2,-1,0\}$. *Green dashed lines* indicate the plateau region where the response mean and variance were measured. (**B**) Voltage responses of photoreceptors to light pulses at intensities $\log_{10} (I/I_{max})=\{-4.0:0.2:0.0\}$, fitted with Hill sigmoid functions. (**C**) Voltage signal variance noise in the plateau ($\sigma^2_V$) shown in relation to the normalized signal average ($\mu_V/V_{max}$); trends (*colored traces*) and 95% confidence bands (*color shade*) obtained by LOESS local regression; *colored bars* indicate the vertical scale (1 mV$^2$). (**D**) Weber fractions in the four quartiles of normalized responses ($V/V_{max}$). *Boxes* show the median and interquartile range, *whiskers* show the full range, *points* represent individual photoreceptors.

### Fig. S8. Visual system modeling

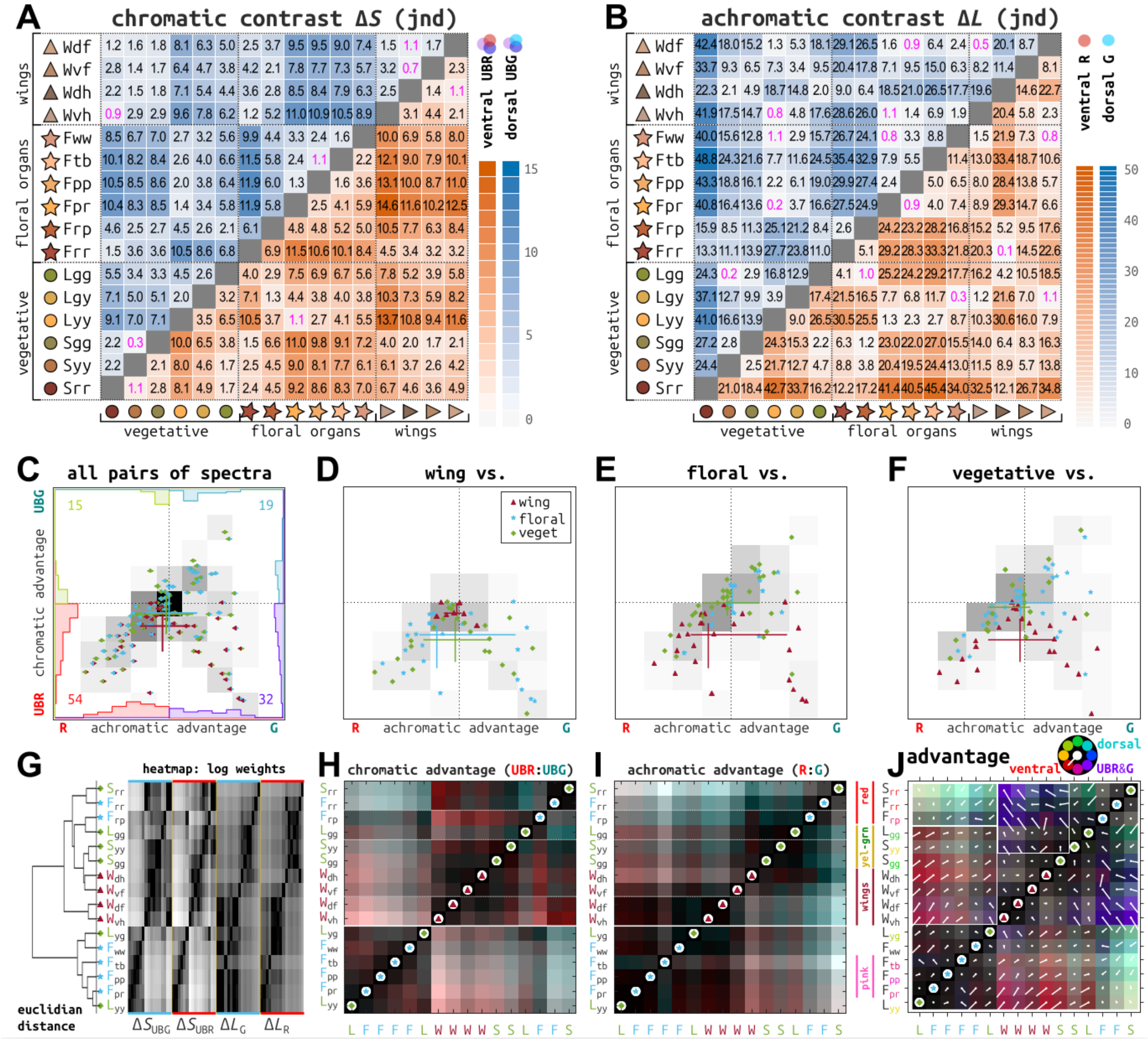


**Figure S8: Comparison of dorsal and ventral chromatic and achromatic systems.**

**(A)** Chromatic distances of object pairs predicted for the dorsal UBG ($\Delta S_{UBG}$, *top-left triangle*, *blue*) and ventral UBR visual systems ($\Delta S_{UBR}$, *bottom-right triangle*, *red*). **(B)** Achromatic (brightness) differences of object pairs predicted for the dorsal G ($\Delta L_G$, *top-left triangle*, *blue*) and ventral R receptor channels ($\Delta L_R$, *bottom-right triangle*, *red*). Marker shapes: vegetative organs (*circles*), flowers (*stars*), wing surfaces (*triangles*); Marker colors based on the object reflectance spectra (main Fig. 4A), modeled for a human observer under D65 illumination. Object codes as in **Fig. 4** and **Table S5**. **(C)** Scatterplot of achromatic advantage (x-axis) vs. chromatic advantage (y-axis) for object pairs, expressed as contrast difference ($x=\Delta L_G-\Delta L_R$, $y=\Delta S_{UBG}-\Delta S_{UBR}$), values taken from (A,B). The data points close to the center have no advantageous contrast detection system, lower left corner indicates advantage for the ventral system (UBR,

R), upper right corner for the dorsal system (UBG, G). **(D,E,F)** Scatterplots for the three object subsets (wings, flowers, vegetative parts) versus the other subsets. *Error crosses* show median and quartiles. Symbol colors/shapes indicate object categories (wing: *brown/triangles*, flowers: *sky/stars*, vegetative parts: *green/diamonds*). **(G)** Dendrogram of objects with Euclidian/Ward clustering using weights $\log_2(\{\Delta S_{\text{UBG}}\ \Delta S_{\text{UBR}}\ \Delta L_{\text{G}}\ \Delta L_{\text{R}}\})$, constrained to positive values (weight 0 shown as *black*). **(H,I)** Heatmaps of chromatic and achromatic advantages. Values $\Delta S_{\text{UBR}}$, $\Delta L_{\text{R}}$ mapped to the red channel, $\Delta S_{\text{UBG}}$, $\Delta L_{\text{G}}$ to the cyan channel. Red and cyan tiles respectively indicate ventral (UBR or R) and dorsal (UBG or G) advantage. Dark and white tiles respectively indicate low and high contrasts in both systems. **(J)** Quiver plot of the advantages. Vectors (*white*) are showing the distance of the points (in C) from the origin. The underlying tiles are colored in hue space: *saturation* encodes vector length as $\{(\Delta S_{\text{UBG}}-\Delta S_{\text{UBR}})^2+(\Delta L_{\text{G}}-\Delta L_{\text{R}})^2\}^{1/2}$, *value* (dark/bright) encodes the sum of contrasts as $(\Delta S^2_{\text{UBG}}+\Delta S^2_{\text{UBR}}+\Delta L^2_{\text{G}}+\Delta L^2_{\text{R}})^{1/2}$, *hue* encodes vector direction. The advantages are color-coded as *red/southwest* for ventral eye, *cyan/northeast* for dorsal eye, *magenta/southeast* (UBR&G), *orange/northwest* (UBG&R), see *color wheel*. Bright and dark tiles indicate easily and hardly discriminable pairs, respectively.

### Fig. S9. Thermal noise and sensitivity

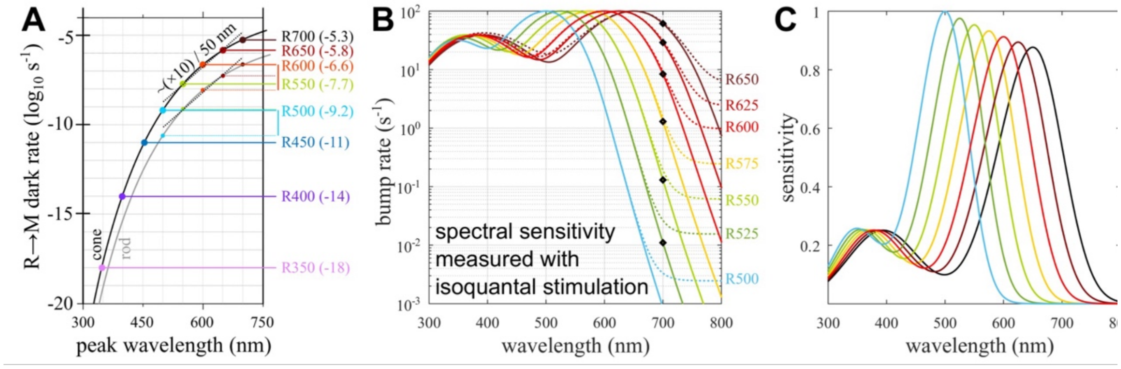


**Figure S9. Thermal noise and sensitivity of rhodopsins. (A)** Thermal (dark) rate for R→M conversion for vertebrate visual pigments is higher for rhodopsins with red-shifted peak absorption wavelengths (Figure 5c, (51)). In the range 550~650 nm, the dark rate multiplies ~10× for 50 nm shift (~1.6× for 10 nm shift). Rhodopsin with the absorption peak at 600 nm has thermal conversion rate $10^{-8.0}$~$10^{-6.6}$ $s^{-1}$. **(B)** Govardovskii templates (*solid traces*) for rhodopsins with peak absorption wavelengths 350~650 nm. *Dotted traces* simulate a photoreceptor spectral sensitivity measurement with isoquantal stimulation peak set to 1000 bumps/s. The dark rates from (A) were scaled to elicit 10 bumps/s for rhodopsin with absorbance peak at 600 nm. **(C)** Conceptual model where red shifted rhodopsins have lower peak sensitivity.

### Fig. S10. Wing reflections

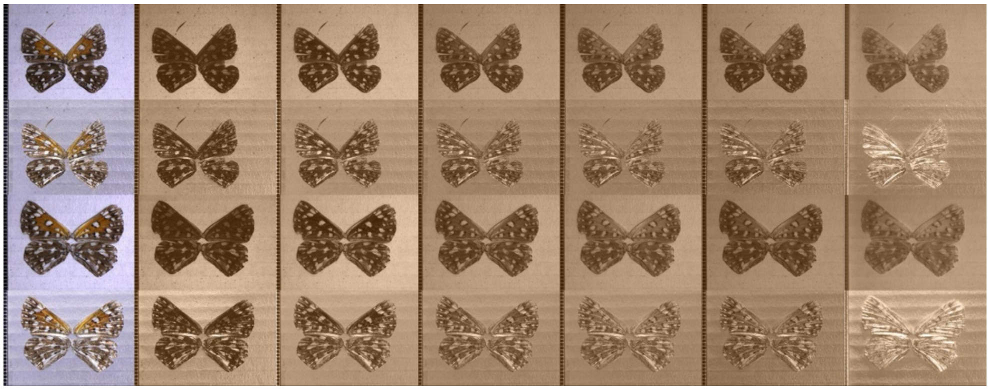

**Figure S10. Diffuse and specular reflections from *Apodemia mormo* wing macrophotographs.** Rows 1&3 show median stack projections of two specimens, simulating a diffuse illuminant. Rows 2&4 show maximum stack projections, simulating a specular illuminant. *Left column:* RGB images. *Columns 2-7*: LED 365 nm, blue, green, red channels of the RGB image shown in the left column, LED 620 nm, LED 850 nm.

### Supporting Tables

**Table S1.** Summary of *Apodemia* host plant literature.

| Species | Larval Hostplants<br>* = most commonly reported |
| --- | --- |
| *1) Apodemia mormo* | *Eriogonum compositum*[13]<br>*Eriogonum corymbosum*[13]<br>*Eriogonum elatum*[13]<br>*Eriogonum fasciculatum* [2, 14, 16]<br>*Eriogonum heermannii* [7, 14, 18]<br>*Eriogonum kearneyi* [18]<br>*Eriogonum kennedyi* [16]<br>*Eriogonum latifolium* [1]<br>*Eriogonum microthecum*[7, 14, 18]<br>*Eriogonum niveum*[14]<br>*Eriogonum nundum* [2, 14, 18]<br>*Eriogonum plumatella* [2]<br>*Eriogonum sphaerocephalum*[14]<br>*Eriogonum umbellatum* [7, 14, 15-18]<br>***Eriogonum wrightii**** [2, 5- 7, 9, 12- 16, 18] |
| *2) Apodemia virgulti* | *Eriogonum cinereum* [1]<br>***Eriogonum fasciculatum**** [1-12,14,16, 18]<br>*Eriogonum kennedyi* [7, 14, 18]<br>*Eriogonum parvifolium* [14, 18]<br>*Eriogonum wrightii* [14, 16, 18] |
| *3) Apodemia mejicanus* | *Eriogonum deflexum* [7, 14]<br>*Eriogonum deserticola* [14]<br>*Eriogonum fasciculatum* [2]<br>***Eriogonum inflatum**** [1, 7, 14, 18]<br>*Eriogonum insigne* [7, 18]<br>*Eriogonum jamesii* [14]<br>*Eriogonum nundum* [7, 14]<br>*Eriogonum plumatella* [14, 18]<br>*Eriogonum wrightii* [14] |
| *4) Apodemia duryi* | *Krameria glandulosa* [1]<br>*Krameria* sp. [14] |

**References**

[1]Opler & Powell, 1961 (8); [2]Emmel & Emmel, 1973 (65); [3]Orsak 1977 (66); [4]Langston 1981 (67); [5]Garth & JW, 1986 (9); [6]Scott 1986 (12); [7]Pratt & Ballmer, 1991 (10); [8]Emmel, 1988 (68); [9]Opler & Tilden, 1999 (69); [10]Pratt, 2000 (70); [11]Heath, 2004 (71); [12]Monroe & Monroe, 2004 (72); [13]James & Nunnallee, 2011 (73); [14]Pratt et al., 2011 (11); [15]Young-Mathews, 2012 (74); [16]Davenport, 2018 (75); [17]Montalvo et al., 2018 (76); [18]Emmel et al., 2025 (77).

**Table S2.** Riodinid species used for *COI* barcoding, eye RNA-seq, and opsin phylogenetic reconstruction.

| Species names | Subfamily | Tribe[c] |
| --- | --- | --- |
| *Ancyluris meliboeus eudaemon*[a] | Riodininae | Riodinini |
| *Detritivora* sp.[a] | Riodininae | Riodinini |
| *Chorinea* sp.[a] | Riodininae | Riodinini |
| *Apodemia* (*Neoapodemia*) *zela* [b] | Riodininae | Emesidini |
| *Hyphilaria nicia*[a] | Riodininae | Mesosemiini |
| *Mesene phareus*[a] | Riodininae | Symmachiini |
| *Napaea (Cremna) actoris*[a] | Riodininae | Eurybiini |
| *Thisbe irenea*[a] | Riodininae | Nymphidiini |

[a]Collection on May 3rd, 2019 at Pimpilana Lodge, Napo Province, Ecuador. Export permit to the US: #MAAE-DBI-CM-2021-0208); [b] Collection on August 16th 2017, Harshaw Creek Rd, St Cruz Co., AZ; [c] Classification after Seraphim et al (2018)(2).

**Table S3.** Govardovski template parameter estimates* for LWRh2 pigment

| Parameter name | Symbol | Low light | Broadband | Weighted ** | Label |
|---|---|---|---|---|---|
| Measurement repetitions | $n$ | 6 | 11 | | |
| R alpha peak wavelength (nm) | $\lambda_{\alpha R}$ | 604±7 | 598±2 | 599±3 | **R600** |
| M alpha peak wavelength (nm) | $\lambda_{\alpha M}$ | 507±7 | 512±3 | 511±4 | **M510** |
| Isosbestic wavelengths (nm) | $\lambda_{iso,V}$<br>$\lambda_{iso,G}$ | | 417±4<br>555±2 | | |
| Absorbance difference extrema (nm) | $\lambda_{max}$<br>$\lambda_{min}$ | | 503±2<br>607±2 | | |
| R beta to alpha peak absorption ratio | $r_{\beta R}$ | 0.42±0.29 | 0.27±0.12 | 0.29±0.16 | |
| M beta to alpha peak absorption ratio | $r_{\beta M}$ | 0.20±0.20 | 0.04±0.15 | 0.09±0.18 | |
| Beta peak absorbance excess*** | $r_{\beta \Delta}$ | 0.25±0.05 | 0.17±0.06 | 0.21±0.07 | |
| M to R alpha peak absorption ratio | $q_{\alpha}$ | 1.60±0.35 | 1.34±0.05 | 1.34±0.08 | |

* estimates given as mean±SD

** calculated from the estimates obtained by the two measurements weighted by $1/SD^2$

*** the relation between the beta peak parameters in this model is approximately $r_{\beta \Delta} = r_{\beta R} - q_{\alpha} \cdot r_{\beta M}$

**Table S4.** Wing and plant categories used in the visual modeling methods and figures

| Object | Code Fig 4, Fig S8 | Objects | # Measurements |
| --- | --- | --- | --- |
| Dorsal forewing | Wdf | 12 | 36 |
| Ventral forewing | Wvf | 12 | 36 |
| Dorsal hindwing | Wdh | 12 | 36 |
| Ventral hindwing | Wvh | 12 | 36 |
| Flower, white | Fww | 10 | 50 |
| Flower, red tips, pink base | Ftb | 1 | 5 |
| Flower, pink | Fpp | 3 | 14 |
| Flower, pink, slight red | Fpr | 1 | 5 |
| Flower, red, slight pink | Frp | 2 | 10 |
| Flower, red | Frr | 4 | 20 |
| Leaf, green | Lgg | 10 | 50 |
| Leaf, yellow-green | Lyg | 5 | 20 |
| Leaf, yellow | Lyy | 3 | 15 |
| Stem, green | Sgg | 5 | 25 |
| Stem, yellow | Syy | 1 | 5 |
| Stem, red | Srr | 4 | 20 |

**Table S5.** Noise-to-signal ratios and Weber fractions estimated from electrophysiological intensity–response recordings of female photoreceptors of *A. mormo*.

| Cell Type | Measured #cells | Signal average | Quartile $V/V_{max}$ | NSR (mean) | NSR (SD) | Weber bee | Weber (mean) | Weber (SD) | Weber (min) | Weber (max) |
|---|---|---|---|---|---|---|---|---|---|---|
| | | | 1 | . | . | | 0.851 | 0.311 | 0.578 | 1.233 |
| | | | 2 | . | . | | 0.228 | 0.038 | 0.181 | 0.268 |
| **UV** | 4 | 1 | 3 | . | . | 0.13 | **0.138** | 0.044 | 0.088 | 0.186 |
| | | | 4 | . | . | | 0.069 | 0.013 | 0.053 | 0.085 |
| | | | 1 | . | . | | 0.778 | 0.419 | 0.482 | 1.074 |
| | | | 2 | . | . | | 0.165 | 0.008 | 0.160 | 0.171 |
| **B** | 2 | 1 | 3 | . | . | 0.06 | **0.123** | 0.005 | 0.120 | 0.127 |
| | | | 4 | . | . | | 0.074 | 0.010 | 0.068 | 0.081 |
| | | | 1 | 0.482 | 0.127 | | 0.197 | 0.052 | 0.091 | 0.283 |
| | | | 2 | 0.165 | 0.041 | | 0.067 | 0.017 | 0.038 | 0.096 |
| **G** | 10 | 6 | 3 | 0.109 | 0.028 | 0.12 | **0.045** | 0.011 | 0.027 | 0.061 |
| | | | 4 | 0.104 | 0.035 | | 0.042 | 0.014 | 0.016 | 0.060 |
| | | | 1 | 0.600 | 0.170 | | 0.245 | 0.070 | 0.131 | 0.391 |
| | | | 2 | 0.135 | 0.030 | | 0.055 | 0.012 | 0.033 | 0.077 |
| **R** | 15 | 6 | 3 | 0.097 | 0.028 | — | **0.039** | 0.012 | 0.026 | 0.076 |
| | | | 4 | 0.078 | 0.018 | | 0.032 | 0.007 | 0.018 | 0.046 |

Values are summarized by photoreceptor class and response quartile, defined as percentage of the maximum response amplitude ($V_{max}$). For each cell type, responses were grouped into four normalized response ($V/V_{max}$) quartile ranges. The NSR values for green and red photoreceptors were multiplied by $1/\sqrt{6} \sim 0.40$ to consider the noise reduction due to averaging across photoreceptors. The resulting Weber fractions in the third quartile ($Q_3$, 50–75% $V_{max}$, corresponding to the steep part of the photoreceptor response curve) were used as the receptor noise in the visual models (*bold numbers, dark shade*). The values used by Dang et al. (2025) (59) derived from honeybee (78) are shown for comparison. Abbreviations: UV, B, G, R: ultraviolet-, blue-, green-, red-sensitive receptor; *#cells*, number of recorded cells; SD, standard deviation; NSR, noise-to-signal ratio measured in the plateau region of the photoreceptor response ($\sigma_V/\mu_V$, see Figure S7). dots in NSR columns signify that NSR is the same as Weber contrast.

**Table S6.** *Apodemia* species, specimens and collection data.

| Name | Collection locality | Date mm/dd/yy | # | Sex | Fig | Experimental purpose |
|---|---|---|---|---|---|---|
| *A. virgulti* | California, Santa Rosa Highway 74, near Santa Rosa Truck Trail, | 10/23/2024 | 1 | F*b | 1,5 | Intracellular electrophysiology, *COI* & gDNA Sanger sequencing |
| *A. virgulti* | California, Santa Rosa Highway 74, near Santa Rosa Truck Trail, | 10/23/2024 | 2 | F[b] | 1,5 | Intracellular electrophysiology, *COI* & gDNA Sanger sequencing |
| *A. virgulti* | California, Santa Rosa Highway 74 | 10/23/2024 | 3 | F[b] | 1,5 4b,2e | Intracellular electrophysiology, broadband spectroscopy, eyeshine collage, *COI* & gDNA Sanger sequencing |
| *A. mormo* | Washington, Umtanum Campground, 182-S View Point on Manastash Ridge | 08/21/2020 | U3 | M[a] | 1,S1 | Placed in RNA later, individual used for COI & RNA-sequencing |
| *A. mormo* | Washington, Umtanum Campground, 182-S View Point on Manastash Ridge | 08/21/2020 | | 3*M[a]3*F[a] | 3 | *In situ* mRNA hybridization |
| *A. mormo* | Washington, Umtanum Campground, 182-S View Point on Manastash Ridge | 08/21/2020 | U1,U2,U3 , MANF4 | U = M[a]; MANF=F[a] | 6, S5 | Wing reflectance measurements |
| *A. mormo* | Arizona | 05/14/2018 | A3F | F[a] | 2b | Eyeshine |
| *A. mormo* | Arizona | 05/14/2018 | A1M | M[a] | 2c | Eyeshine |
| *A. mormo* | Washington, Manastash Ridge | 09/10/2020 | 44F | F[a] | 2d | Eyeshine |
| *A. deserti (*formerly *A. mejicanus deserti)* | Arizona, Tucson Mountains | 10/20/1976 | | M | 4a | Low light spectroscopy |
| *A. virgulti* | California, Reared by John Emmel, Hemet | 08/26/1987 | | F | 4a | Low light spectroscopy |
| *A. virgulti* | California, Reared by John Emmel, Hemet | 08/13/1987 | | M | 4d | Partial bleach |
| *A. virgulti* | California, Reared by John Emmel, Hemet | 08/24/1987 | | M | 4a | Low light spectroscopy |
| *A. virgulti* | California, Reared by John Emmel, Hemet | 09/05/1987 | | F | 4d | Partial bleach |
| *A. virgulti* | California, Reared by John Emmel, Hemet | na/na/1988 | | F | 4e | Pupillary sensitivity |

[a] sex determination by inspection of genitalia; [b] sex determination based on W chromosome genotyping; na, not available

**Table S7.** Primers used to amplify *COI* and transmembrane domains 2 and 5 in *LWRh1* and *LWRh2* in three *Apodemia virgulti* butterflies, to amplify *COI* in other riodinids, and to synthesize *LWRh* cRNA probes.

| Target | Forward Primer (5' to 3') | Reverse Primer (5' to 3') | PCR Product Size (bp) | Annealing Temperature |
| --- | --- | --- | --- | --- |
| **Genotyping wild-caught *A. virgulti* butterflies** | | | | |
| *CO1* Fragment 1: LCO (LCO1490) - HCO (HCO2198) | TTTCTACTAATCATAAAGATATTGG[a] | TAAACTTCTGGATGACCAAAAAATCA | 708 | 45°C |
| *CO1* Fragment 2: Jerry (C1-J-2183) - Pat (TL2-N-3014) | CAACATTTATTTTGATTTTTTGG | ATCCATTACATATAATCTGCCATA | 875 | 45°C |
| *LWRh1* TM2 | CAGCTATTATGAATTTGGTCATTTTCC | CGCGAAGAGTTGAAAGCTTT | 212 | 52°C |
| *LWRh1* TM5 | CCAGAAGGTAACATGACTGCT | ATTAGTATCGTTGACTAACACCCA | 269 | 54°C |
| *LWRh2* TM2 | CTGCATAACCGCATTCTCAGG | ATGGTCAGTGGTTTTGCTGC | 578 | 58°C |
| *LWRh2* TM5 | ACTGCTTGCGGAACCAACTC | AGAATGAAGAAGTAAGAGTAGC | 122 | 50°C |
| W Chromosome | CGCTTCGGCATAGGCAATAG | AAATACCCGCTCTACAACCCC | 500 | 58°C |
| **Species barcoding field-collected Riodinids** | | | | |
| *COI* Fragment 1: LCO1490/Nancy | GGTCAACAAATCATAAAGATATTGG[b] | CCCGGTAAAATTAAAATATAAACTTC | 710 | 49°C |
| *COI* Fragment 2: TN2126/Hobbes | TTGAYCCTGCAGGTGGWGGAG | AAATGTTGNGGRAAAATGTTA | 400-500 | 49°C |
| **In vitro transcription cRNA** (T7 promoter) **in *A. mormo*** | | | | |
| *LWRh1* | CGTTTCGCCCCAATTGAGGCC | TAATACGACTCACTATAGGGTGATTTTCGCTGTCTCAAATACACCT | 900 | 60°C |
| *LWRh2* | GGAGTTGCTGCTCTGCAGAGCTG | TAATACGACTCACTATAGGGAGTTAGACCGGCCCCATGAATACCG | 912 | 60°C |

[a] (79) https://doi.org/10.1007/s10841-012-9494-z.

[b] (1). http://dx.doi.org/10.1016/j.ympev.2015.08.006

### Legends for Datasets S1 to S4

Link at FigShare https://figshare.com/s/5c4f8a448d72669a00e0
Dataset S1: Partial *LWRh* sequences for *A. virgulti* 1-3, *LWRh* sequences of *H.lucina*
Dataset S2: *COI* barcoding for riodinid taxa in Table S2
Dataset S3: Tabulated spectral sensitivities, determined with single-cell recording
Dataset S4: Reflectance data (wings and plant parts) and visual modeling

### SI references


1. M. Espeland *et al.*, Ancient Neotropical origin and recent recolonisation: Phylogeny, biogeography and diversification of the Riodinidae (Lepidoptera: Papilionoidea). *Mol Phyl Evol* **93**, 296-306 (2015).
2. N. Seraphim *et al.*, Molecular phylogeny and higher systematics of the metalmark butterflies (Lepidoptera: Riodinidae). *Systematic Entomology* **43**, 407-425 (2018).
3. J. Zhang, J. Shen, Q. Cong, N. Grishin, Genomic analysis of the tribe Emesidini (Lepidoptera:Riodinidae). *Zootaxa* **4668**, 475-488 (2019).
4. M. Trujano-Ortega *et al.*, Two new genera of metalmark butterflies of North and Central America (Lepidoptera, Riodinidae). *Zookeys* 10.3897/zookeys.729.20179, 61-85 (2018).
5. J. Zhang, Q. Cong, J. Shen, L. Song, N. V. Grishin (2026) A Taxonomic Overview of the Apodemia mormo Complex from a Genomic Perspective. in *The taxonomist report of the international lepidoptera survey*, pp 1-60.
6. B. Proshek *et al.*, Genetic evaluation of the evolutionary distinctness of a federally endangered butterfly, Lange’s Metalmark. *BMC Evolutionary Biology* **15**, 73 (2015).
7. J. Dupuis *et al.*, Genomic data indicate ubiquitous evolutionary distinctiveness among populations of California metalmark butterflies. *Conservation Genetics* **19**, 1097–1108 (2018).
8. P. Opler, J. A. Powell, Taxonomic and Distributional Studies on the Western Components of the *Apodemia mormo* Complex (Riodinidae). *Journal of the Lepidopterists' Society* **15**, 145-171 (1961).
9. J. Garth, T. JW, *California butterflies*. A. Smith, Ed., California Natural History Guides series (The regents of the University of California, United States of America, 1986).
10. G. Pratt, G. Ballmer, Three Biotypes of *Apodemia mormo* (Riodinidae) in the Mojave Desert. *Journal of the Lepidopterists' Society* **45**, 48-57 (1991).
11. G. Pratt, J. Emmel, G. D. Bernard, The Buckwheat Metalmarks. *Am Butterflies* **19**, 4-31 (2011).
12. J. A. Scott, *The Butterflies of North America: A Natural History and Field Guide* (Standford University Press, Standford, California, 1986), pp. 667.
13. T. D. T. o. L. P. Consortium *et al.*, Sequence locally, think globally: The Darwin Tree of Life Project. *Proceedings of the National Academy of Sciences* **119**, e2115642118 (2022).
14. N. Huang, H. Li, compleasm: a faster and more accurate reimplementation of BUSCO. *Bioinformatics* **39** (2023).
15. C. J. Wright, L. Stevens, A. Mackintosh, M. Lawniczak, M. Blaxter, Comparative genomics reveals the dynamics of chromosome evolution in Lepidoptera. *Nature Ecology & Evolution* **8**, 777-790 (2024).
16. F. Frentiu, G. Bernard, M. Sison-Mangus, A. Van Zandt Brower, A. Briscoe, Gene Duplication Is an Evolutionary Mechanism for Expanding Spectral Diversity in the Long-Wavelength Photopigments of Butterflies. *Mol Biol Evol* **24**, 2016-2028 (2007).
17. C. J. Wright *et al.*, Project Psyche: reference genomes for all Lepidoptera in Europe. *Trends in Ecology & Evolution* **40**, 1234-1250 (2025).
18. J. Sanchez-Soriano, A. Briscoe, Distinct transposable elements shape genomic architecture at the extremes of butterfly genome size. *Manuscript*.
19. A. Untergasser *et al.*, Primer3--new capabilities and interfaces. *Nucleic Acids Res* **40**, e115 (2012).
20. M. Kearse *et al.*, Geneious Basic: An integrated and extendable desktop software platform for the organization and analysis of sequence data. *Bioinformatics* **28**, 1647-1649 (2012).
21. M. Garber, M. Grabherr, M. Guttman, C. Trapnell, Computational methods for transcriptome annotation and quantification using RNA-seq. *Nature* **8**, 421-423 (2011).
22. F. A. Simão, R. M. Waterhouse, P. Ioannidis, E. V. Kriventseva, E. M. Zdobnov, BUSCO: assessing genome assembly and annotation completeness with single-copy orthologs. *Bioinformatics* **31**, 3210-3212 (2015).
23. D. M. Bryant *et al.*, A Tissue-Mapped Axolotl De Novo Transcriptome Enables Identification of Limb Regeneration Factors. *Cell reports* **18**, 762-776 (2017).
24. A. Dang *et al.*, Graded opsin co-expression along the butterfly retina fine tunes the spectral sensitivity of a colour-opponent cell across the visual field. *J Comp Physiol A Neuroethol Sens Neural Behav Physiol* **212**, 245-258 (2026).
25. T. W. Cronin, T. H. Goldsmith, Quantum efficiency and photosensitivity of the rhodopsin ⇌ metarhodopsin conversion in crayfish photoreceptors. *Photochemistry and Photobiology* **36**, 447-454 (1982).
26. D. Stavenga, J. Schwemer, "Visual pigments of invertebrates" in Photoreception and vision in invertebrates*,* M. Ali, Ed. (Plenum Press Springer, New-York, 1984), vol. 74, pp. 11-61.
27. D. G. Stavenga, On visual pigment templates and the spectral shape of invertebrate rhodopsins and metarhodopsins. *J Comp Physiol A Neuroethol Sens Neural Behav Physiol* **196**, 869–878 (2010).
28. V. Govardovskii, N. Fyhrquist, T. Reuter, D. Kuzmin, K. Donner, In search of the visual pigment template. *Visual Neurosciences* **17**, 509-528 (2000).
29. P. Pirih, Reflection Spectroscopy of Bistable Visual Pigments in Living Butterflies. *Applied Spectroscopy* 10.1177/00037028261481892, 00037028261481892 (2026).
30. W. H. Miller, G. D. Bernard, Butterfly glow. *Journal of Ultrastructure Research* **24**, 286-294 (1968).
31. D. G. Stavenga, M. Kinoshita, E. C. Yang, K. Arikawa, Retinal regionalization and heterogeneity of butterfly eyes. *Naturwissenschaften* **88**, 477–481 (2001).
32. R. A. R. Childers *et al.*, A hypothesis for robust polarization vision: an example from the Australian imperial blue butterfly, *Jalmenus evagoras*. *Journal of Experimental Biology* **226**, jeb244515 (2023).
33. D. G. Stavenga, Reflections on colourful ommatidia of butterfly eyes. *Journal of Experimental Biology* **205**, 1077-1085 (2002).
34. P. Pirih, A. Meglič, D. Stavenga, K. Arikawa, G. Belušič, The red admiral butterfly’s living light sensors and signals. *Faraday Discussions* **223**, 81-97 (2020).
35. K. J. Vanhoutte, D. G. Stavenga, Visual pigment spectra of the comma butterfly, *Polygonia c-album*, derived from in vivo epi-illumination microspectrophotometry. *J Comp Physiol A Neuroethol Sens Neural Behav Physiol* **191**, 461-473 (2005).

36. A. Blake, P. Pirih, X. D. Qiu, K. Arikawa, Compound eyes of the small white butterfly *Pieris rapae* have three distinct classes of red photoreceptors. *J Comp Phys A* **205**, 553-565 (2019).
37. M. Ilić *et al.*, Simple and complex, sexually dimorphic retinal mosaic of fritillary butterflies. *Philos Trans R Soc Lond B Biol Sci* **377**, 20210276 (2022).
38. G. D. Bernard, Bleaching of rhabdoms in eyes of intact butterflies. *Science* **219**, 69-71 (1983).
39. G. D. Bernard, Dark-Processes Following Photoconversion of Butterfly Rhodopsins. *Biophysics of Structure and Mechanism* **9**, 277-286 (1983).
40. D. G. Stavenga, R. C. Hardie, Metarhodopsin control by arrestin, light-filtering screening pigments, and visual pigment turnover in invertebrate microvillar photoreceptors. *Journal of Comparative Physiology A* **197**, 227-241 (2011).
41. W. C. Smith, T. H. Goldsmith, Localization of retinal photoisomerase in the compound eye of the honeybee. *Visual Neuroscience* **7**, 237-249 (1991).
42. M. Wakakuwa, K. Arikawa, K. Ozaki, A novel retinol-binding protein in the retina of the swallowtail butterfly, *Papilio xuthus*. *European journal of biochemistry* **270**, 2436-2445 (2003).
43. A. Briscoe, G. D. Bernard, A. Szeto, L. Nagy, R. White, Not all butterfly eyes are created equal: Rhodopsin absorption spectra, molecular identification, and localization of ultraviolet-, blue-, and green-sensitive rhodopsin-encoding mRNAs in the retina of *Vanessa cardui*. *J Comp Neurol* **458**, 334-349 (2003).
44. A. Briscoe, G. Bernard, Eyeshine and spectral tuning of long wavelength-sensitive rhodopsins: no evidence for red-sensitive pho- toreceptors among five Nymphalini butterfly species. *J Exp Biol* **208**, 687-696 (2005).
45. G. D. Bernard, D. G. Stavenga, Spectral sensitivities or retinular cells measured in intact, living flies by an optical method. *J Comp Phys A* **134**, 95-107 (1979).
46. A. Steiner, R. Paul, R. Gemperlein, Retinal receptor types in *Aglais urticae* and *Pieris brassicae* (Lepidoptera), revealed by analysis of the electroretinogram obtained with Fourier interferometric stimulation (FIS). *Journal of Comparative Physiology A* **160**, 247-258 (1987).
47. P. Pirih *et al.*, The giant butterfly-moth Paysandisia archon has spectrally rich apposition eyes with unique light-dependent photoreceptor dynamics. *Journal of Comparative Physiology A* **204**, 639-651 (2018).
48. P. Pirih, M. Ilić, A. Meglič, G. Belušič, Opponent processing in the retinal mosaic of nymphalid butterflies. *Philosophical Transactions of the Royal Society B: Biological Sciences* **377**, 20210275 (2022).
49. G. D. Bernard, "Noninvasive optical techniques for probing insect photoreceptors" in Biomembranes Part H: Visual pigments and purple membranes I, Methods in Enzymology*,* P. L, Ed. (Academic Press, New York, 1982), vol. 81, pp. 752-759.
50. M. A. Liénard *et al.*, The evolution of red colour vision is linked to coordinated rhodopsin tuning in lycaenid butterflies. *Proc. Natl. Acad. Sci. U.S.A.* **118** e2008986118 (2021).
51. D.-G. Luo, W. W. S. Yue, P. Ala-Laurila, K.-W. Yau, Activation of Visual Pigments by Light and Heat. *Science (New York, N.Y.)* **332**, 1307-1312 (2011).
52. S. B. Laughlin, P. G. Lillywhite, Intrinsic noise in locust photoreceptors. *The Journal of Physiology* **332**, 25-45 (1982).
53. F. Schmeling *et al.*, Opsin expression, physiological characterization and identification of photoreceptor cells in the dorsal rim area and main retina of the desert locust, *Schistocerca gregaria*. *J Exp Biol* **217**, 3557-3568 (2014).
54. J. Schindelin *et al.*, Fiji: an open-source platform for biological-image analysis. *Nature Methods* **9**, 676-682 (2012).
55. P. Vukusic, D. G. Stavenga, Physical methods for investigating structural colours in biological systems. *Journal of The Royal Society Interface* **6**, S133-S148 (2009).
56. J. Eaton, D. Bateman, S. Hauberg, R. Wehbring (2026) GNU Octave version 11.3.0 manual: a high-level interactive language for numerical computations.
57. A. D. Briscoe, Reconstructing the ancestral butterfly eye: focus on the opsins. *J Exp Biol* **211**, 1805-1813 (2008).
58. M. Kawasaki, M. Kinoshita, M. Weckström, K. Arikawa, Difference in dynamic properties of photoreceptors in a butterfly, *Papilio xuthus*: possible segregation of motion and color processing. *Journal of Comparative Physiology A* **201**, 1115-1123 (2015).
59. A. Dang *et al.*, Trichromacy is insufficient for mate detection in a mimetic butterfly. *Communications Biology* **8**, 189 (2025).
60. K. J. McCulloch *et al.*, Sexual Dimorphism and Retinal Mosaic Diversification following the Evolution of a Violet Receptor in Butterflies. *Molecular Biology and Evolution* **34**, 2271-2284 (2017).
61. J. Ledamoisel *et al.*, Coordinated evolution of opsin genes in iridescent blue butterfly species diversified within tropical forest habitats. *bioRxiv* https://doi.org/10.1101/2025.06.13.659549 (2026).
62. V. Llaurens, M. Joron, M. Théry, Cryptic differences in colour among Müllerian mimics: how can the visual capacities of predators and prey shape the evolution of wing colours? *Journal of Evolutionary Biology* **27**, 531-540 (2014).
63. R. Maia, H. Gruson, J. A. Endler, T. E. White, pavo 2: New tools for the spectral and spatial analysis of colour in r. *Methods in Ecology and Evolution* **10**, 1097-1107 (2019).
64. G. Bernard, J. Douglass, T. Goldsmith, Far-red sensitive visual pigment of a metalmark butterfly. *Invest Ophthalmol* **29**, 350 (1988).
65. T. Emmel, J. Emmel, *The Butterflies of Southern California*, Science Series (Natural History Museum of Los Angeles County, Los Angeles, California, 1973).
66. L. J. Orsak, *The butterflies of Orange County, California (Research series - Museum of Systematic Biology ; no. 4)* (Center for Pathobiology, University of California, California, Irvine, 1977), pp. 349.
67. R. Langston, The Rhopalocera of Santa Cruz Island, California. *The Journal of Research on the Lepidoptera* **18**, 24-35 (1981).
68. T. Emmel, *Systematics of Western North American Butterflies* (Mariposa Press, Gainsville, Florida, 1988).
69. P. Opler, J. W. Tilden, *A field guide to Western Butterflies*, Peterson Field Guide (Houghton Mifflin Harcourt, ed. 2nd, 1999), pp. 560.
70. G. Pratt (2000) Terrestrial Arthropods of Edwards Air Force Base, 1996-1998. (Army Engineer Research and Development Center, Vicksburg, MS, Edwards Air Force Base, CA: Environmental Science,

Biology), pp i–iv + 1–32 + A31–A62 + 32 unnumbered pages.

71. F. Heath, *An Introduction to Southern California Butterflies* (Mountain Press Publishing Company, Missoula, Montana, 2004).

72. L. Monroe, G. Monroe, *Butterflies and Their Favorite Flowering Plants: Anza-Borrego Desert State Park and Environs* (Merryleaf Press, Julian, California, 2004), pp. 136.

73. D. James, D. Nunnallee, *Life histories of Cascadia butterflies* (Oregon State University, Oregon, USA, 2011), pp. 447.

74. A. Young-Mathews (2012) Plant fact sheet for sulphur-flower buckwheat (*Eriogonum umbellatum*). (USDA-Natural Resources Conservation Service, Plant Materials Center, Corvallis, OR).

75. K. Davenport, *Lepidoptera of North America 15. Butterflies of southern California in 2018: updating Emmel and Emmel's 1973 Butterflies of Southern California* (California, 2018), pp. 175.

76. A. Montalvo, E. Riordan, J. Beyers (2018) Plant profile for *Eriogonum fasciculatum*, Updated 2018. ed U. D. o. Agriculture (U.S. Department of Agriculture, Forest Service, Pacific Southwest Research Station, Riverside, CA), p 25.

77. J. Emmel, T. Emmel, S. Mattoon, *The butterflies of California* (Florida Museum Florida 2025), pp. 854.

78. M. Vorobyev, R. Brandt, D. Peitsch, S. Laughlin, R. Menzel, Colour thresholds and receptor noise. *Vision Research* **41**, 639-653 (2001).

79. B. Proshek *et al.*, *Apodemia mormo* in Canada: population genetic data support prior conservation ranking. *Journal of Insect Conservation* **17**, 155-170 (2013).
